# Sex modulates the transcriptomic response of human monocyte-derived macrophages to *Mycobacterium tuberculosis*

**DOI:** 10.64898/2026.12.21.775761

**Authors:** Lara Buer, Inken Wohlers, Annika Bea, Helena Fehling, Lars Eggers, Linda von Borstel, Christian Utpatel, Stefan Niemann, Hanna Lotter, Bianca E. Schneider

## Abstract

Tuberculosis affects men approximately twice as often as women, yet the biological mechanisms underlying this disparity remain insufficiently understood. We analyzed the transcriptomes of *M. tuberculosis*-infected human monocyte-derived macrophages from 14 healthy donors (7 female, 7 male) to investigate sex differences in macrophage responses to infection. Despite comparable bacterial uptake and intracellular growth, male and female macrophages developed distinct inflammatory responses to *M. tuberculosis* infection. While infection triggered a strong, largely shared core transcriptional response in macrophages from both sexes, differences emerged in the regulation of coordinated immune transcriptional programs rather than in individual genes or the overall magnitude of the response. Female macrophages showed stronger interferon-related responses, whereas male macrophages exhibited a more pronounced NF-κB/TNF-associated inflammatory profile, accompanied by higher TNF protein production. Given the central roles of interferon and TNF signaling in shaping host defense and immunopathology during tuberculosis, these distinct inflammatory profiles may contribute to sex-specific differences in disease susceptibility and outcome.

**Abstract Highlights:**

- Sex-balanced profiling uncovers distinct inflammatory programs in human macrophages
- Comparable bacterial uptake and growth contrast with sex-specific inflammatory responses
- Female macrophages exhibit stronger interferon-related transcriptional responses
- Male macrophages display enhanced TNF-associated inflammatory activity

## Introduction

Tuberculosis (TB), caused by *Mycobacterium tuberculosis* complex (Mtbc) strains, is the leading cause of death from a single infectious agent and remains a major global health challenge^1^. Macrophages are central to the host response against Mtbc strains, serving as the primary cellular target of infection and a key orchestrator of innate and adaptive immunity^2^. Upon encountering Mtbc, macrophages initiate a complex response involving phagocytosis, inflammatory signaling, and metabolic reprogramming. This response is critical for controlling bacterial replication and shaping the overall immune outcome. However, Mtbc strains have evolved sophisticated mechanisms to survive within macrophages, often by manipulating host cell functions to establish a persistent infection^2–4^.

The macrophage response is highly dynamic and context-dependent, influenced by factors such as the local microenvironment, pathogen load, and host genetics^3,5,6^. Increasing evidence suggests that biological sex may also play a significant role in shaping macrophage function^7–10^. Female macrophages often exhibit enhanced expression of innate immune genes and increased antimicrobial activity. However, sex-dependent differences in inflammatory cytokine production and immune regulation may further shape the balance between effective pathogen control and inflammation-associated tissue damage^11–13^. These differences are shaped by sex chromosomes, sex hormones, and the tissue environment, and vary depending on the pathogen and experimental context^14^.

Notably, TB disproportionately affects men, who experience higher incidence, more severe disease, and increased mortality compared with women^15–18^, reflecting a broader male bias observed across many infectious diseases^7,19^. Although traditionally attributed largely to gender-related behavioral and socioeconomic factors, several epidemiological studies have identified male sex as an independent correlate of pulmonary TB, even after adjustment for established risk factors^20–22^. These observations have prompted increasing interest in the biological mechanisms underlying sex differences in TB pathogenesis. Using mouse models that isolate biological sex differences from gender-related influences, we and others have recapitulated the male bias observed in human TB, with males exhibiting more rapid disease progression and earlier mortality following *M. tuberculosis* infection^23,24^. The increased susceptibility in male mice is associated with an exaggerated pulmonary inflammatory response and more severe pathology^23–25^. Consistent with this observation, more recent studies have identified sex-dependent transcriptional programs in mouse lung macrophages, with male macrophages exhibiting a more inflammatory immune-activation profile, whereas female macrophages show enhanced expression of pathways associated with phagocytosis, autophagy and tissue homeostasis^26^. However, whether biological sex influences human macrophage responses to *M. tuberculosis* infection remains largely unexplored.

In this study, we performed a comprehensive transcriptomic analysis of human monocyte-derived macrophages from seven healthy male and seven healthy female donors. We first defined the core macrophage response to *M. tuberculosis* H37Rv infection across both sexes, revealing extensive pro-inflammatory and metabolic reprogramming. We subsequently assessed whether the macrophage response to infection differed between male and female donors at the level of gene expression and pathway regulation. Despite comparable bacterial uptake and intracellular growth, male and female macrophages exhibited distinct inflammatory programs, characterized by stronger interferon-related responses in female cells and a more pronounced NF-κB/TNF-associated profile in male cells. These findings demonstrate that sex differences in the macrophage response to *M. tuberculosis* H37Rv are not simply a consequence of differences in bacterial burden or overall response magnitude, but involve distinct patterns of immune regulation. By defining both shared and sex-dependent components of the human macrophage response, our study provides new insights into the cellular basis of sex differences in TB.

## Methods

### Human samples and ethics

All experiments involving human material were performed in accordance with the Declaration of Helsinki. The study was approved by the Ethics Committee of the University of Lübeck (reference no. 2025-364). Donor material was provided by the BioMaterialBank Nord (Research Center Borstel). Written informed consent was obtained from all donors. Peripheral blood was collected from healthy adult male and female volunteers (20-45 years old) at the internal blood donation service from the Research Center Borstel. Whole blood samples were processed and utilized for subsequent experimental procedures.

### *M. tuberculosis* strains and culture

*M. tuberculosis* H37Rv was grown in Middlebrook 7H9 broth (BD Biosciences, Franklin Lakes, USA) supplemented with 10% v/v OADC (Oleic acid, Albumin, Dextrose, Catalase) enrichment medium (BD Biosciences, Franklin Lakes, USA), 0,2% v/v Glycerol and 0,05% v/v Tween 80 to logarithmic growth phase (OD_600_ 0.2 - 0.4) and aliquots were frozen at -80°C. For dsRed expressing *M. tuberculosis* (kindly provided by Norbert Reiling) Hygromyocin (50 µg/mL) was added to the growth medium. Viable cell number in thawed aliquots was determined by plating serial dilutions onto Middlebrook 7H11 agar plates supplemented with 10% v/v heat-inactivated bovine serum followed by incubation at 37°C for 3-4 weeks. For in vitro infection assays, *M. tuberculosis* stocks were diluted in appropriate cell culture medium at a multiplicity of infection (MOI) of 0.5 to 2, depending on the experimental condition.

### Isolation of human primary CD14^+^ monocytes

Following dilution of whole blood samples 1:1 in PBS, human peripheral blood mononuclear cells (PBMCs) were isolated using 50 mL SepMate™ tubes (StemCell) in accordance with the manufacturer’s protocol. Remaining erythrocytes in the isolated cell fraction were lysed with erythrocyte lysis buffer (155 mM NH4Cl, 10 mM KHCO3, 0.1 mM EDTA in sterile ddH2O). Lysis was terminated by adding three volumes of PBS. For monocyte isolation, PBMCs were pelleted by centrifugation (5 min, 350 × g, 4°C) and washed with 2 mL MACS buffer (2 mM EDTA, 0.5% protease-free BSA in PBS). The isolation of CD14+ monocytes from PBMCs was performed on ice using the magnetic-activated cell sorting (MACS) MicroBeads system (Miltenyi Biotec) following the manufacturer’s protocol. PBMCs were centrifuged (300 × g for 10 minutes at 4 °C) with 1× MACS buffer (40 μL per 1 × 10^7 cells). The cell pellet was then resuspended in 20 μL of anti-human CD14 MicroBeads per 1 × 10^7 total cells and mixed thoroughly. After 15 minutes of incubation at 4 °C, the cell suspension was diluted with 2 mL of 1× MACS buffer per 1 × 10^7 cells and centrifuged. Cells (up to 1 × 10^8) were resuspended in 500 μL of 1× MACS buffer and subjected to magnetic separation using MS and LS columns as per the manufacturer’s instructions. CD14+ monocytes were isolated by positive selection accordingly.

### Generation of human primary monocyte-derived macrophages

Following isolation, CD14+ monocytes were cultured in complete RPMI 1640 medium without phenol red, supplemented with 10% charcoal-stripped, heat-inactivated (56 °C; 30 minutes) fetal calf serum (csFCS) and 2 mM L-glutamine. FCS was charcoal-stripped to reduce endogenous steroid hormone levels. To this end, 50 mL FCS was incubated overnight at 4 °C with 1 g activated charcoal under gentle agitation. Charcoal was removed by centrifugation at 2000 rpm for 15 minutes at 4 °C, and the supernatant was sterile-filtered through a 0.2 μm membrane. Monocyte differentiation into macrophages was induced by culturing cells in the presence of human macrophage colony-stimulating factor (M-CSF) at 10 ng/mL for 7 days.

### Transcriptome sequencing

Short-read RNA sequencing (RNA-Seq) data were obtained from 14 human donors (7 male and 7 female), which served as biological replicates. Macrophages were profiled under uninfected and *M. tuberculosis* -infected conditions (MOI 2 for 20 hours). As a phagocytosis control, macrophages that were incubated with 0.2 µm carboxylate-modified red fluorescent polystyrene latex beads (MERCK) at an MOI=2 for 20 h were included in the analysis (5 male and 5 female). RNA was extracted with TRIzol® reagent (Invitrogen) as recommended by the manufacturer. Following phase separation induced by 200 μL chloroform per mL TRIzol (3 min incubation), samples were centrifuged at 12,000 × g for 15 min at 4 °C, and RNA was collected from the aqueous phase. RNA was purified using the RNA Clean & Concentrator-5 kit (Zymo Research) following the manufacturer’s instructions. RNA concentration and purity were determined by NanoDrop spectrophotometry, and samples were diluted 1:10 in RNase-free water and stored at -80 °C. RNA concentration was determined using a Qubit fluorometer with the Qubit RNA (HS/BR) Assay Kit (Thermo Fisher Scientific). RNA integrity was subsequently assessed using an on-chip automated electrophoresis process, utilizing an Agilent 5200 Bioanalyzer with an Agilent RNA kit and the corresponding 2100 Expert software. Only RNA samples with high quality (RNA integrity number >7.0) were used for library preparations. The libraries were prepared from 250 ng total RNA using the Zymo-Seq RiboFree® Total RNA Library Kit (Zymo Research) containing universal rRNA depletion, following the manufacturer’s instructions. Samples were sequenced with 2x 100bp on the Illumina NextSeq 2000.

### Transcriptome data analyses

RNA-Seq data were analyzed using a community Snakemake RNA-seq workflow (version 2.8.4; https://github.com/snakemake-workflows/rna-seq-kallisto-sleuth), which performs transcript quantification using kallisto^27^ and differential expression analysis using sleuth^28^. Transcript abundance was quantified against the Ensembl human transcriptome reference (release 113). Raw and processed sequencing reads were assessed using FastQC (www.bioinformatics.babraham.ac.uk/projects/fastqc/), and aggregate quality control statistics, including mapping metrics, were compiled with MultiQC^29^.

### Differential gene expression analysis

Differential expression analyses were performed using likelihood ratio tests implemented in sleuth. To account for the paired experimental design and donor-specific variability, donor was included as a covariate in the statistical model. Models were constructed to evaluate the effects of infection status, sex, and their interactions as appropriate for each comparison. Multiple testing correction was performed using the Benjamini–Hochberg procedure. Transcripts with an FDR (false discovery rate)-adjusted p-value below 0.05 were considered statistically significant; these adjusted p-values are hereafter referred to as q-values.

### Principal component analysis

Principal component analysis (PCA) was performed using the 1,000 most variable genes after selecting the highest expressed transcript per gene and retaining transcripts with a minimum normalized log2 expression value of 6. PCA and clustered heatmaps were used to assess sample clustering with respect to donor, sex, and bead treatment.

### Gene set and pathway enrichment

Functional enrichment analysis was conducted within the workflow using SPIA^30^ for KEGG^31^ and Reactome^32^ pathway analyses and GOATOOLS^33^ for Gene Ontology enrichment.

### Singscore

To compare biological programs rather than single genes, each gene set was summarized into a single rank-based score per sample using singscore^34^. For each sample independently, singscore ranks genes by expression from lowest to highest (rankGenes). For each gene set, the mean rank of its member genes was then computed. This mean was normalized to the theoretical minimum and maximum mean rank for a set of that size and centered to range from −0.5 to 0.5 (simpleScore). Higher scores indicate that the set’s genes are positioned towards the top of a sample’s expression ranking. Because scores depend only on within-sample ranks, they are independent of the other samples in the dataset. Scored gene sets comprised named gene sets obtained from MSigDB — macrophage polarization (GSE5099_CLASSICAL_M1_VS_ALTERNATIVE_M2_MACROPHAGE_UP and _DN, ImmuneSigDB), HALLMARK_GLYCOLYSIS, REACTOME_CITRIC_ACID_CYCLE_TCA_CYCLE, REACTOME_MITOCHONDRIAL_TRANSLATION, HALLMARK_REACTIVE_OXYGEN_SPECIES_PATHWAY and a set of eight succinate dehydrogenase (SDH) complex and assembly genes (*SDHA–D* and *SDHAF1–4*; subset of Reactome R-HSA-71403) enrichment scores were compared between uninfected and infected samples using two-sided Wilcoxon rank-sum tests, with p-values adjusted by the Benjamini–Hochberg method.

### Gene set-level comparison of sex-specific effect sizes

With seven donors per sex, the gene-level differential expression testing has limited power to detect small effects. Coordinated small effects across functionally related genes can be detected more sensitively at the level of gene sets. To compare the infection response between the sexes across functional gene sets, a gene-level aggregation approach was used. In contrast to the sample-level singscore analysis, this approach does not summaries each set into one score per sample. Instead, it uses the effect sizes estimated for each gene by the differential expression model. For each gene in a set, the absolute infection effect in female donors (|β_female|) and in male donors (|β_male|) was taken from the sex-resolved infection contrasts. The difference |β_male| − |β_female| was then tested against zero across all genes of the set using a two-sided paired Wilcoxon signed-rank test. In this test, genes rather than donors are the units of analysis. Gene sets were obtained from the MSigDB collections via the msigdbr package^35,36^. In total, 28 gene sets covering interferon responses, inflammatory and innate immune signaling, and macrophage metabolism were analyzed (Suppl. Fig. S5). Based on their established roles in *M. tuberculosis*–macrophage interactions, 6 pathways were examined in more detail. In addition to that we curated a focused set of 21 NF-κB target genes from the HALLMARK set (HALLMARK_TNFA_SIGNALING_VIA_NFKB) based on their documented regulation by NF-κB including pro-inflammatory cytokines and growth factors (TNF, IL1A, IL1B, IL6, IL12B, CSF2), chemokines (CXCL1, CXCL2, CXCL3, CXCL8, CCL2, CCL3, CCL4, CCL5, CCL20), negative feedback regulators of NF-κB signaling (NFKBIA, TNFAIP3), cell surface molecules involved in adhesion and co-stimulation (ICAM1, CD40), and inducible enzymes involved in prostaglandin synthesis and antioxidant defense (PTGS2, SOD2)^35,37^.

Within each figure, p-values were adjusted across the predefined gene sets tested using the Benjamini-Hochberg method, with an adjusted p < 0.05 considered significant. For the focused TNF-NF-κB target set, the direction of the sex bias was additionally evaluated. In infected cells, the sign of the sex contrast (higher in male or higher in female donors) was determined for each gene, and the proportion of male-biased genes was tested against a null expectation of 0.5 using a two-sided exact binomial test.

### Transcription factor (TF) activities

Transcription factor (TF) activities were inferred from the differential expression results using prior knowledge of TF–target relationships. TF regulons were taken from DoRothEA^38^. DoRothEA is a curated collection of TF-target interactions. Each interaction is annotated with its mode of regulation (activation, +1; repression, −1) and with a confidence level from A (highest) to E (lowest), based on the amount of supporting evidence. Interactions with confidence A to C were used. Regulons with fewer than five target genes present in the data were excluded. The input for each contrast was the per-gene sleuth β coefficient (estimating log fold change, natural-log scale). A positive score indicates that activated targets are shifted upwards and repressed targets downwards relative to non-target genes. This is consistent with increased TF activity. A negative score indicates the opposite. The model corresponds to the univariate linear model (ULM) of decoupleR^39^. Activities were computed for the pooled infection contrast and the sex-resolved contrasts (sex_in_uninfected and sex_in_infected) with p-values adjusted per contrast by Benjamini–Hochberg. For the targeted TF activity analysis, TFs were restricted to reliable regulons (A/B confidence with ≥1 target in the union of the MSigDB Hallmark gene sets INFLAMMATORY_RESPONSE, TNFA_SIGNALING_VIA_NFKB and INTERFERON_GAMMA_RESPONSE^35^). This filter was introduced because regulons supported only by C-level evidence and lacking immune targets produced uninterpretable signals in the genome-wide analysis.

### Venn analysis

To identify genes responding to infection in a sex-specific manner, differential expression was analyzed separately in female and male donors (infection_in_female and infection_in_male contrasts). Genes were considered differentially expressed at qval < 0.05 and |β| > 1, using the infection-specific q-value (donor effects excluded). Female- and male-specific gene sets were defined by set operations: genes significant in both sexes (intersection), female-specific (significant in females only), and male-specific (significant in males only). Over-representation analysis of the resulting gene sets was performed with clusterProfiler (KEGG) and ReactomePA (Reactome), mapping gene symbols to Entrez IDs via org.Hs.eg.db, with a minimum of five genes per set and Benjamini-Hochberg correction (p < 0.05).

### Correlation analysis

To test whether *ACOD1* expression is linked to macrophage polarization, an M1 score and an M2 score were calculated for each sample using singscore. The M1 score was based on genes higher in M1 than in M2 macrophages (GSE5099_CLASSICAL_M1_VS_ALTERNATIVE_M2_MACROPHAGE_UP, MSigDB). The M2 score was based on genes higher in M2 than in M1 macrophages (GSE5099_CLASSICAL_M1_VS_ALTERNATIVE_M2_MACROPHAGE_DN). Each score was then compared with *ACOD1* expression in the same sample. Spearman rank correlation was used across all 28 samples (14 donors, each uninfected and infected).

### Macrophage infection for high-content screening assays

Mature macrophages were infected with *M. tuberculosis*-dsRed (MOI 0.5) and either fixed at 4 hours post infection (hpi; representing bacterial uptake) or at 5 days post infection (dpi) with 2% paraformaldehyde (PFA) for 20 h. Fixed cells were counterstained with DAPI (4′,6-diamidino-2-phenylindole, 1µg/ml) for 5 min; DAPI preferentially binds AT-rich DNA and fluoresces blue (excitation ∼358 nm, emission ∼461 nm), making it suitable as a nuclear counterstain in multicolor fluorescence imaging.

### Image acquisition and analysis

Two-dimensional microscopy images were acquired using the confocal, high-content microscope Opera Phenix Plus® (Revvity) equipped with a 20× water immersion objective lens. Single-cell detection was performed in the DAPI channel (excitation: 405 nm; emission: 435-480 nm; exposure time: 350-400 ms; laser power: 100%), while the dsRed-expressing mycobacteria were detected in the dsRed channel (excitation: 561 nm, emission: 570-630 nm; laser power: 100%). Fluorescent images (15-30 fields per well) were acquired at seven different planes along the z-axis (first plane = -11 μm, last plane = 1 μm, distance between planes = 2 μm) to enhance axial resolution.

Image analysis of acquired microscopy data was performed using Harmony software® (version 4.6) with customized parameters outlined in Table S1. The pipeline was originally established for Leishmania-infected hMdMs and adapted for analysis of *M. tuberculosis* infection^40^. The analysis sequence was composed of modular processing steps, referred to as building blocks (Table S1). Initially, all confocal fluorescence channel images were merged to define the input image, followed by segmentation to identify image objects. Macrophage viability was assessed by counting DAPI-stained nuclei using signal intensity and size criteria within the "Find Nuclei" block. Cytoplasmic regions were delineated via detection of DAPI background staining using the "Find Cytoplasm" block. Intracellular *M. tuberculosis* was detected as fluorescent spots within the DAPI and dsRed channels localized inside cell bodies by the "Find Spots" block, enabling quantification of total bacterial numbers and infected macrophage proportions. Object properties such as intensity and morphology were computed for each segmented component. Final readouts, including total macrophage and bacteria counts, percentage of infected macrophages, and mean parasite load per infected cell, were generated using the "Define Results" block.

### Multiplex immunoassay

Macrophages were infected with *M. tuberculosis* H37Rv at an MOI 2 for 24 h. The concentration of TNF in cell supernatants was quantified by LEGENDplex™ (Human inflammation panel 1, Biolegend) according to the manufacturer’s instructions. Data were acquired on a MACSQuant 10 flow cytometer (Miltenyi) and analysed with the LEGENDplex™ software (Biolegend).

### Quantitative real-time polymerase chain reaction

qRT-PCR was performed to determine the relative amount of specific mRNA transcripts of interest by using LightCycler® 480 SYBR Green I Master (Roche). CDNA was used at a 1:5 dilution with 1 µl cDNA per sample. Then 9 µl of the master mix (LC480 kit) was added to each sample. The master mix consisted of 0.2 µl primer mix, 5 µl 2x SYBR Green Master, 3.8 µl H2O for each sample. In addition to measuring the samples, it is important to analyze the standard curves of the genes of interest for further analysis. For this purpose, all samples were pooled to a final volume of 15 µl before pipetting a serial dilution of this pooled sample for standard generation (100 %, 50 %, 10 %,… to 0.1 % and 0 % sample in H2O). 1 µl of each dilution of cDNA was pipetted into each well, adding 9 µl of master mix. The plate was gently sealed with foil and vortexed, centrifuged at 1000 rpm for 1 minute and placed directly into the LightCycler 480. The gene of interest was TNF (forw:CTCCTTCCTGATCGTGGCAG rev:AAGATGATCTGACTGCCTGGG) and *RPS9* was used as a reference gene (forw:GAGCTGTACAGAAAGAGGGC rev:GAGCTGTATTACCACGTGCA). For quantification, a standard curve was generated from a serial dilution of (pooled cDNA / standard), and crossing point (Cp) values were plotted against log input to obtain a linear regression. Sample transcript levels were interpolated from this standard curve (per gene). *TNF* expression was then normalized to *RPS9* and expressed as a normalized *TNF*/*RPS9* ratio.

## Statistical analysis

If not indicated otherwise, statistical analyses were carried out using GraphPad Prism software (v. 10.0.1). Statistical tests are provided in the individual figure legends and corresponding text.

## Use of AI tools

During the preparation of this work, the authors used Claude (Anthropic) to improve the language of the text. After using this tool, the authors reviewed and edited the content as needed and take full responsibility for the content of the publication. R scripts for data visualization and statistical analysis were developed with the assistance of Claude (Anthropic). All code was reviewed, tested, and validated by the authors, and all analyses were performed and verified by the authors.

## Data availability

Raw RNA sequencing data have been deposited in the European Genome-phenome archive (EGA) under accession EGAS50000002352 (https://ega-archive.org/studies/EGAS50000002352). Complete differential expression workflow result files, as well as transcriptome profiling scripts and figures, are available through FAIRDOMHub under https://fairdomhub.org/projects/546.

## Results

### *M. tuberculosis* H37Rv infection triggers a pro-inflammatory transcriptional program in human macrophages

We performed bulk RNA sequencing of primary human monocyte-derived macrophages from 14 healthy male and female donors infected with *M. tuberculosis* H37Rv to generate a well-powered and sex-resolved reference dataset. Gene expression profiles of *M. tuberculosis* H37Rv-infected macrophages were compared to uninfected controls to identify infection-specific transcriptional signatures, with latex bead-treated cells used to distinguish infection-driven changes from phagocytosis-related effects.

Principal component analysis (PCA) revealed clear separation of samples by treatment condition (Fig. 1A), with two distinct, non-overlapping clusters corresponding to uninfected (yellow) and *M. tuberculosis*-infected (red) samples, a pattern independently confirmed by unsupervised hierarchical clustering (Suppl. Fig. 1A). Notably, bead-treated samples (light yellow) clustered closely with uninfected controls, indicating that the cellular response to live *M. tuberculosis* H37Rv is distinct from that elicited by inert particles, and is not simply a consequence of phagocytic uptake.

**Figure 1:**
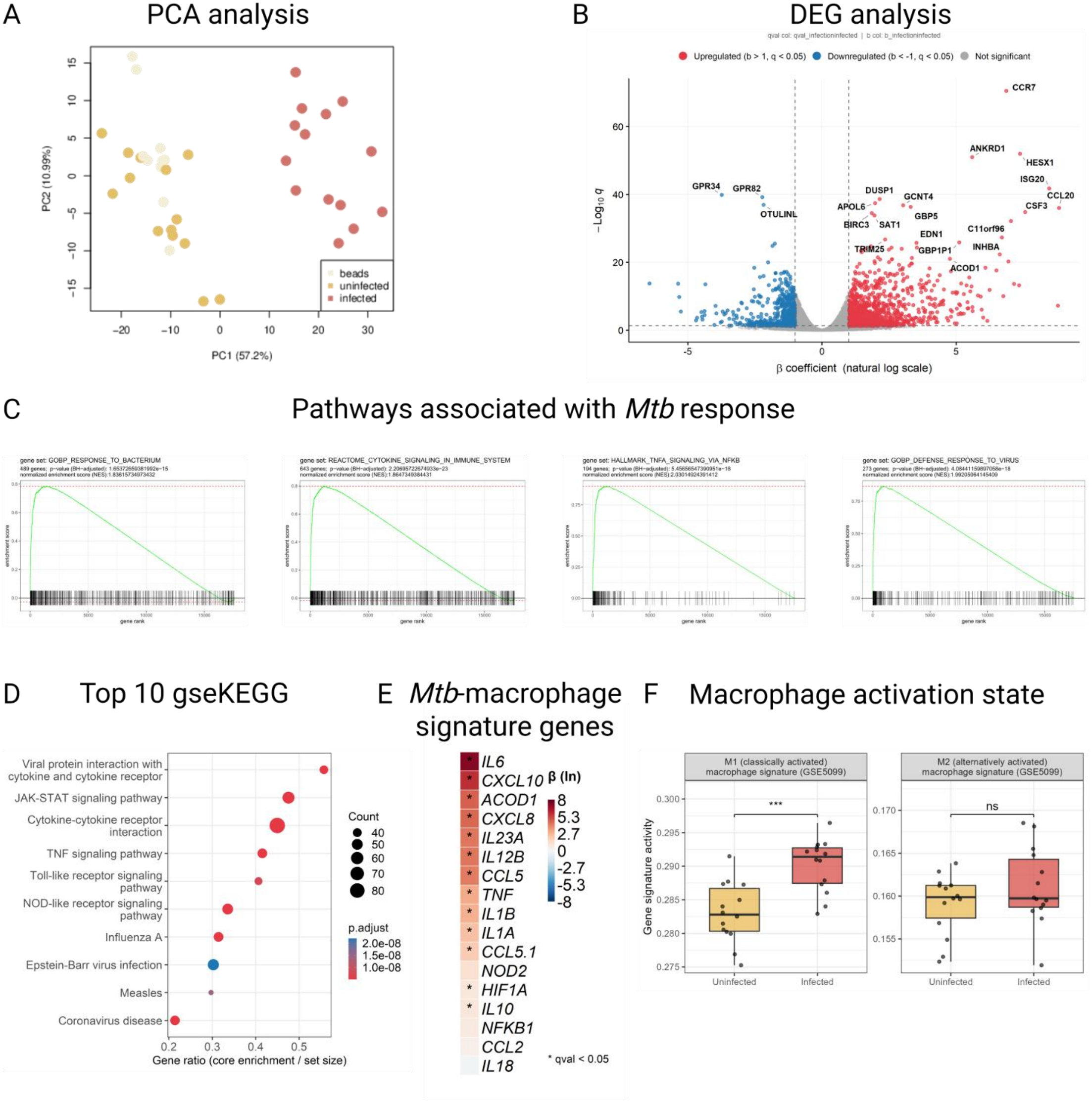
*M. tuberculosis* infection induces a dominant pro-inflammatory transcriptional response in human macrophages. (A) Principal component analysis of uninfected and *M. tuberculosis*-infected hMdMs using the 1,000 most variable genes. (B) Volcano plot of differentially expressed genes upon infection. Red, upregulated (β > 1, q < 0.05); blue, downregulated (β < −1, q < 0.05); grey, not significant. (C) GSEA enrichment plots for selected gene sets ranked by infection effect size. (D) Top 10 enriched KEGG pathways by GSEA. Dot size indicates the number of core enrichment genes; color indicates adjusted p value. (E) Infection-induced effect sizes of *M. tuberculosis* -macrophage signature genes. (F) M1 and M2 macrophage signature activity (GSE5099) in uninfected and infected hMdMs. hMdMs were infected with *M. tuberculosis* H37Rv (MOI 2) for 20 h; n = 14 donors. β, effect size (natural log scale) from a paired sleuth model; q, Benjamini-Hochberg-adjusted p value. In (E), *q < 0.05. In (F), each dot represents one donor; boxplots show median and interquartile range; (paired Wilcoxon test; ***p < 0.001; ns, not significant).

In total, 9,660 canonical gene transcripts were differentially expressed between uninfected and M. tuberculosis H37Rv-infected macrophages, with 5,066 downregulated and 4,594 upregulated (Fig. 1B. Of the significantly upregulated transcripts, 1,526 showed a large effect size (β > 1 on the natural-log scale, corresponding to a fold change of >2.7), representing the most strongly induced transcripts (Suppl. Fig. 1B). These included key mediators of innate immunity, such as pro-inflammatory cytokines (*TNF, IL6, IL1A, IL1B*), chemokines (*CXCL8, CXCL10, CCL20*), and interferon-stimulated genes (*IFIT2, MX1, ISG20*) (Fig. 1B).

GO term analysis revealed significant enrichment of pathways related *to response to bacterium, defense response to virus, cytokine signaling in immune system*, and hallmark *TNF signaling via NF-κB* in *M. tuberculosis* infected macrophages -hallmarks of innate immune activation (Fig. 1C). Consistent with this, GSEA of the KEGG pathway database - based on genes ranked by β coefficient- identified the top 10 activated pathways shown in Figure 1D, dominated by a strong inflammatory and antiviral signature. This included significant enrichment of cytokine signaling, TNF signaling, JAK-STAT, Toll-like receptor, and NOD-like receptor pathways - key drivers of innate immunity - and several virus-associated pathways, including *’Influenza A’*, *’Epstein-Barr virus infection’*, *’Measles’*, and *’Coronavirus disease’*. Together, these pathways reflect the broad macrophage response to *M. tuberculosis* H37Rv, consistent with a pronounced type I interferon pro-inflammatory signature.

Next, the expression of selected genes representing the canonical macrophage response to *M. tuberculosis* H37Rv infection was ranked by their β coefficient. The panel included cytokines (*IL6, IL23A, IL12B, TNF, IL1B, IL1A, IL10, IL18*), chemokines (*CXCL10, CXCL8, CCL5, CCL2*) and key regulators of innate immunity (*ACOD1, NOD2, HIF1A, NFKB1, iNOS*). All genes except *IL18* and *CCL2* showed significant induction (qval < 0.05), with robust upregulation of central mediators such as *TNF, CXCL10,* and *ACOD1* (Fig. 1D). Consistent with its limited role in human macrophages^41^, *iNOS* was detected at low levels, below the threshold for differential expression analysis. To assess donor heterogeneity, the log counts of these marker genes are displayed per donor, revealing consistent infection-induced upregulation (Suppl. Fig. 1C).

Using the classical-versus-alternative macrophage activation signature (GSE5099, ImmuneSigDB), single-sample scores revealed a selective induction of the M1 program upon *M. tuberculosis* H37Rv infection (Fig. 1E). The M1 signature score was significantly higher in infected than in uninfected macrophages, whereas the M2 signature score did not differ between conditions. This indicates that at the early stage of infection, infection shifts the macrophage transcriptional state toward classical (M1) activation.

Taken together, *M. tuberculosis* H37Rv infection induced a pro-inflammatory transcriptional program in human macrophages, including canonical M1-associated markers and a prominent type I interferon signature.

### *M. tuberculosis* H37Rv infection reprograms macrophage metabolism toward glycolysis and engages the *ACOD1*–itaconate axis

A hallmark of pro-inflammatory (M1-like) macrophage activation is profound metabolic reprogramming that supports antimicrobial and inflammatory functions. At 20 hpi, *M. tuberculosis* H37Rv infection enriched multiple metabolic GO terms, including several pathways involved in lipid regulation (Fig. 2A). Within the *lipid metabolic process* (GO:0006629, FDR 1.1e⁻⁷; ≈38 up / 42 down), several enzymes involved in lipid-mediator metabolism were upregulated (*PLA1A, ALOX15B, CH25H*), whereas genes involved in lipid uptake, fatty-acid desaturation, oxidation and transcriptional regulation of lipid metabolism (*CD36, FADS1/2, LTA4H, ACOX1* and *PPARG*) were downregulated. Similarly, the *fatty acid metabolic process* (GO:0006631, FDR 5.7e⁻⁴; 18 up / 24 down) showed reduced expression of genes involved in fatty acid synthesis, uptake and oxidation, including *FASN, CD36, CROT*, and *PCCA/PCCB* (Suppl. Fig. 2). Together with the concurrent enrichment of cholesterol metabolism, these changes indicate a shift away from mitochondrial fatty acid oxidation toward altered lipid handling and increased lipid-mediator metabolism, consistent with M1-like metabolic reprogramming. To further assess metabolic changes, sample-level gene set scores (Singscore) were used to summarize each gene set into a single rank-based value per sample, enabling set-level comparisons using standard statistical methods^34^. The score revealed a non-significant metabolic shift toward glycolysis, with reduced TCA cycle activity and mitochondrial translation in *M. tuberculosis* H37Rv-infected macrophages (Fig. 2B), consistent with GO term analysis. Pathway impact analysis using Reactome independently confirmed this pattern, classifying mitochondrial protein import, mitochondrial translation (initiation, elongation, termination), mitochondrial biogenesis, and the TCA cycle/respiratory electron transport pathway as significantly inhibited (Combined FDR < 0.05; Fig. 2C).

**Figure 2:**
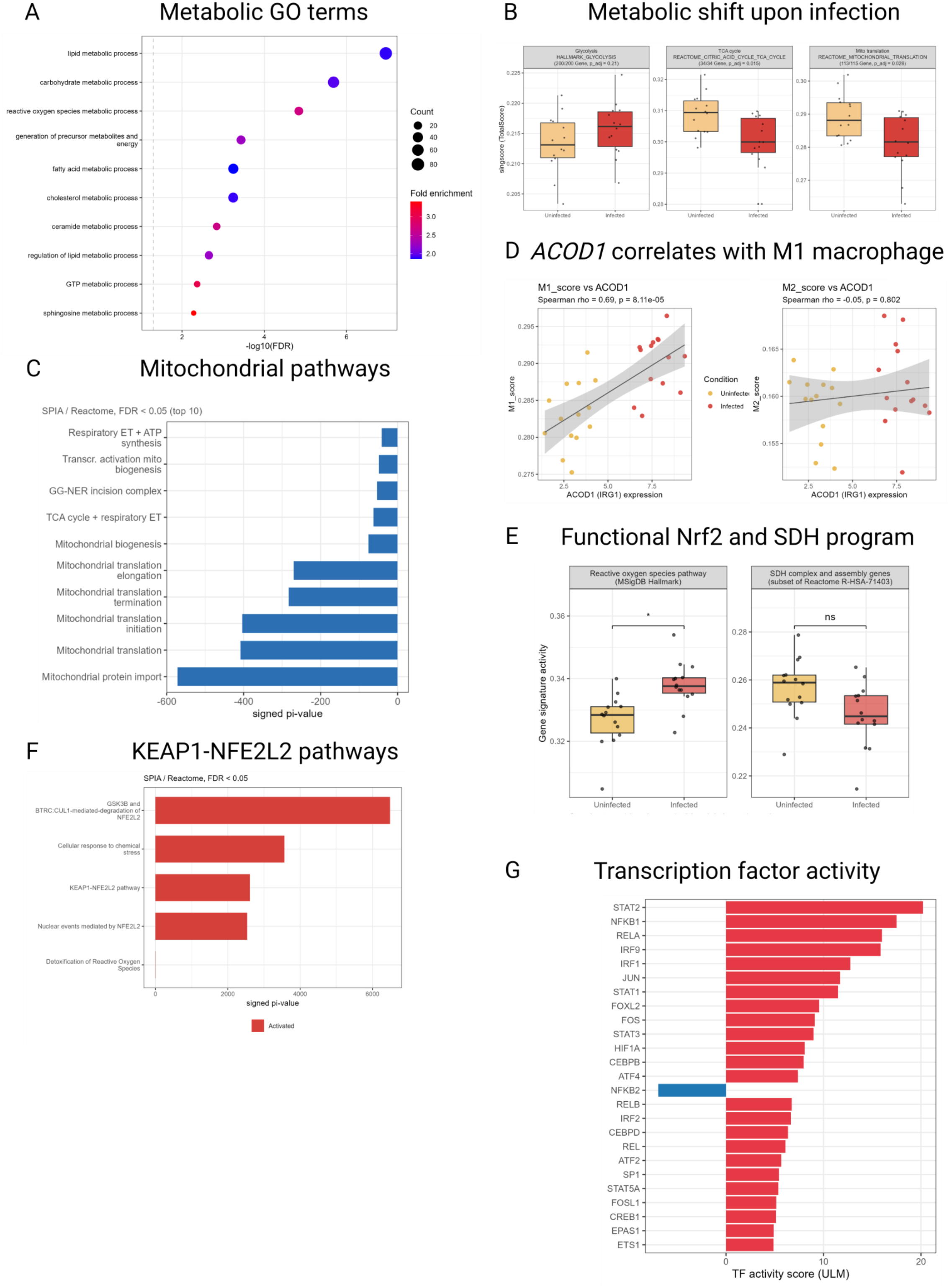
*M. tuberculosis* infection reprograms macrophage metabolism and activates inflammatory profile. (A) GO biological process terms filtered for metabolism terms enriched among all differentially expressed genes upon infection. The x axis shows −log10(FDR) (Benjamini-Hochberg); the dashed line indicates FDR = 0.05. Dot size indicates the gene count; color indicates fold enrichment. (B) Signature scores for glycolysis (HALLMARK), TCA cycle and mitochondrial translation (Reactome) in uninfected and infected hMdMs. (C) Top 10 mitochondria-associated Reactome pathways identified by SPIA (FDR < 0.05). Negative signed pi-values indicate predicted inhibition. (D) Correlation of *ACOD1* (*IRG1*) expression with M1 (left) and M2 (right) signature scores (GSE5099). Lines show linear fit with 95% confidence interval; Spearman correlation. (E) Signature activity of the HALLMARK reactive oxygen species pathway and succinate dehydrogenase (complex II) genes (Reactome R-HSA-71403). (F) KEAP1-NFE2L2-associated Reactome pathways identified by SPIA (FDR < 0.05). Positive signed pi-values indicate predicted activation. (G) Transcription factor activity upon infection inferred by univariate linear modelling (ULM) using DoRothEA regulons (confidence levels A/B). Top 25 regulators are shown. hMdMs were infected with *M. tuberculosis* H37Rv (MOI 2) for 20 h; n = 14 donors. Analyses are based on the infection effect sizes from a paired sleuth model. In (B), (D) and (E), each dot represents one sample; boxplots show median and interquartile range. In (E), (paired Wilcoxon test; *p < 0.05, **p < 0.01).

Notably, among the most strongly induced genes in *M. tuberculosis* H37Rv-infected macrophages was *ACOD1* (IRG1; Fig. 1B and D), encoding the enzyme that converts cis-aconitate, a TCA cycle intermediate, into itaconate. This reaction effectively blocks the TCA cycle at the aconitase step, directly linking innate immune activation to metabolic reprogramming. Consistent with its role in inflammatory activation, infection-induced *ACOD1* upregulation correlated with the M1, but not the M2, macrophage phenotype score (Fig. 2D). In line with functional activation of the itaconate pathway, infected macrophages showed an increased singscore for the HALLMARK_REACTIVE_OXYGEN_SPECIES_PATHWAY gene set, which includes several Nrf2 target genes, and a decreased singscore for eight succinate dehydrogenase (SDH) genes (SDHA–D and SDHAF1–4; subset of Reactome R-HSA-71403) (Fig. 2E). Together, these findings point to metabolic reprogramming consistent with enhanced antimicrobial defense.

To evaluate the downstream signaling consequences of the observed immunometabolic changes, we performed a Signaling Pathway Impact Analysis (SPIA). The analysis revealed significant perturbations spanning the *NFE2L2* regulatory hierarchy (Fig. 2F). Specifically, we detected significant enrichment of the pathway *GSK3B and BTRC:CUL1-mediated degradation of NFE2L2* (Reactome ID: R-HSA-9762114), followed by the overarching *cellular response to chemical stress* super-pathway (Reactome ID: R-HSA-9711123). In parallel, the canonical *KEAP1-NFE2L2 pathway* (Reactome ID: R-HSA-9755511) and the downstream *nuclear events mediated by NFE2L2* (Reactome ID: R-HSA-9759194) were also significantly altered. These synchronized pathway activations across the Reactome hierarchy parallel the metabolic profile defined by increased glycolysis, decreased OXPHOS, and *ACOD1* upregulation.

To move beyond gene expression profiles and uncover the underlying regulatory drivers of the macrophage response to *M. tuberculosis* H37Rv, we performed transcription factor activity (TFA) inference using DoRothEA regulons (levels A–C) and a univariate linear model^38^. This approach allows us to identify transcription factors that are functionally active during infection, providing mechanistic insight into the regulatory networks shaping the immune response. Applied to the infection response across all donors, the analysis recovered the expected inflammatory regulators (Fig. 2H). *STAT2, IRF9, STAT1*, and *IRF1*, representing the type I IFN–ISGF3 axis, together with *NFKB1* and *RELA*, representing canonical NF-κB signaling, are upregulated in the TF analysis. Together, these findings indicate coordinated activation of type I IFN and NF-κB–dependent transcriptional programs, providing a potential regulatory basis for the inflammatory macrophage response to *M. tuberculosis* H37Rv. These pathways may also contribute to the induction of specific infection-responsive genes, including *ACOD1*.

Together, these findings are consistent with *M. tuberculosis* H37Rv infection promoting an M1-like metabolic shift in human macrophages, characterized by increased glycolytic commitment and reduced mitochondrial activity, accompanied by *ACOD1* induction and transcriptional changes compatible with downstream effects of itaconate, including modulation of inflammatory responses and mitochondrial metabolism.

### Female macrophages show a stronger transcriptional interferon response to *M. tuberculosis* H37Rv

The analyses so far characterized the macrophage response to *M. tuberculosis* H37Rv across all donors, pooling both sexes to define the dominant infection signature. Given the well-documented sex differences in TB susceptibility, we next asked whether this response is sex-specific. As the infection-by-sex interaction test was underpowered given the high donor variability and limited number of donors per sex, and direct sex contrasts recovered almost exclusively Y-chromosomal genes (Suppl. Fig. 3), we performed sex stratified analysis comparable to the analysis performed by Kilinc et al.^42^. Across both sexes, the infection response was driven by a largely shared set of genes, in line with the dominant and highly reproducible infection signature described above (Suppl. Fig. 4). We anticipated that sex differences would be more apparent at the level of pathway activity, regulatory networks and coordinated functional programs^14,43^. GSEA of the ranked gene lists recovered overlapping pathways in both sexes (Viral protein interaction with cytokine and cytokine receptor, IL-17 signaling pathway, Cytokine-cytokine receptor interaction, JAK-STAT signaling pathway, NOD-like receptor signaling pathway) (Fig. 3A and 4A). In females, five of the top 10 ranked pathways are annotated as viral infection-related pathways, which largely reflects the strong overlap of their gene sets with cytokine- and interferon-related pathways and is indicative of a prominent type I interferon response. Across all 28 gene sets tested (Suppl. Fig. S5), interferon response gene sets showed the clearest female bias. Comparing effect sizes of individual genes within gene sets increases statistical power and reduces the multiple-testing burden compared with gene-by-gene comparisons. Both the HALLMARK interferon-α (n = 90 genes) and interferon-γ (n = 187 genes) response gene sets showed a significantly stronger infection response in female macrophages (paired Wilcoxon on |β_male| − |β_female|, interferon-α p.adj = 6.96 × 10⁻⁸, interferon-γ p.adj = 3.45 × 10⁻⁷, Benjamini-Hochberg correction across the seven gene sets shown in Fig. 3B), indicating that the female-biased interferon response encompassed both type I (IFN-α) and type II (IFN-γ) signaling. While interferon-associated transcription factors (*STAT1, STAT2, IRF1, IRF9*) were strongly induced by infection overall (Fig. 2G), their inferred activity did not differ significantly between the sexes in the direct female versus male contrast (sex_in_infected, Suppl. Fig. 3D). Thus, the sex difference in the interferon response was evident at the level of interferon target gene expression, as captured by the HALLMARK interferon gene sets, but was not detectable at the level of individual inferred TFA.

**Figure 3:**
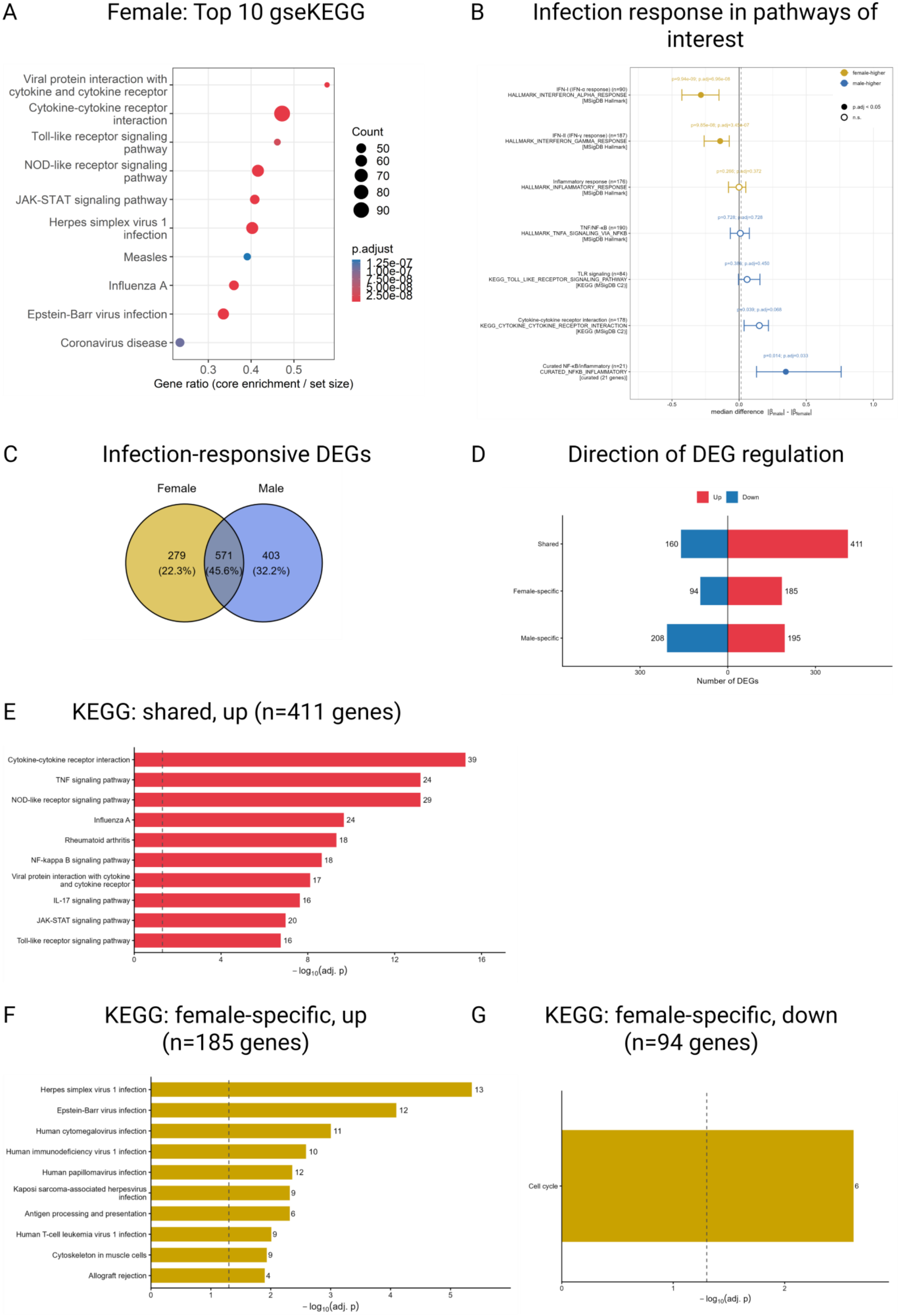
Female macrophages mount a stronger interferon response to *M. tuberculosis*. (A) Top 10 enriched KEGG pathways by GSEA of the infection response in female hMdMs. Dot size indicates the number of core enrichment genes; color indicates adjusted p value. (B) Sex comparison of infection effect sizes within seven selected gene sets of interest. Shown is the median difference |β_male_| − |β_female_| [± 95% CI]; negative values indicate a stronger response in females (yellow), positive values a stronger response in males (blue). Filled symbols, p.adj < 0.05; open symbols, not significant. Gene set sizes are indicated. All 28 gene sets tested are shown in Figure S5. (C) Overlap of infection-responsive DEGs (q < 0.05, |β| > 1) between female and male hMdMs. (D) Number of up- and downregulated DEGs in the shared, female-specific and male-specific sets. (E–G) KEGG over-representation analysis of shared upregulated (E), female-specific upregulated (F) and female-specific downregulated (G) DEGs. Numbers indicate gene counts; dashed lines indicate adjusted p = 0.05. hMdMs were infected with *M. tuberculosis* H37Rv (MOI 2) for 20 h; n = 7 female and 7 male donors. Infection effects were estimated separately for each sex using paired sleuth models. In (B), paired Wilcoxon test on |β_male_| − |β_female_| per gene, with Benjamini-Hochberg correction across the seven gene sets shown. Significance remains upon paired Wilcoxon test on |β_male_| − |β_female_| per gene, with Benjamini-Hochberg correction across all 28 gene sets tested.

**Figure 4:**
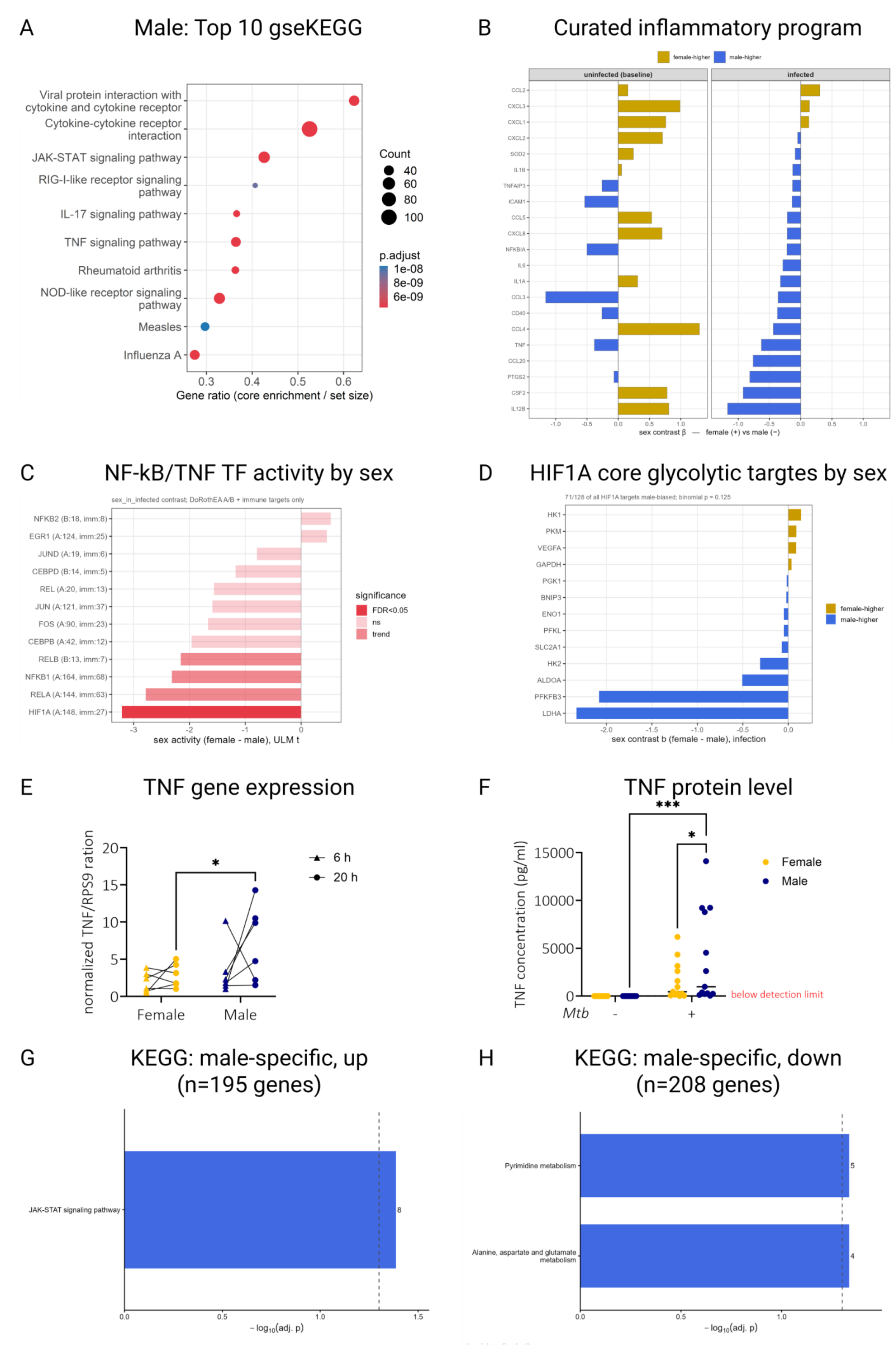
Male macrophages show a selective NF-κB/TNF-biased inflammatory response to *M. tuberculosis*. (A) Top 10 enriched KEGG pathways by GSEA of the infection response in male hMdMs. Dot size indicates the number of core enrichment genes; color indicates adjusted p value. (B) Sex differences in expression of 21 curated NF-κB/inflammatory target genes in uninfected (left) and infected (right) hMdMs. Positive β, higher in females (yellow); negative β, higher in males (blue). (C) Sex differences in inferred activity of NF-κB/TNF-associated transcription factors in infected hMdMs (ULM, DoRothEA A/B regulons restricted to immune targets). Negative values indicate higher activity in males. Numbers indicate the total and immune target counts per regulon. (D) Sex differences in the infection response of core glycolytic HIF1A target genes. Negative values indicate a stronger response in males. HIF1A targets were defined by the DoRothEA regulon (confidence levels A–C). Across all 128 detected HIF1A targets, 71 showed higher expression in male donors (one-sided binomial test, p = 0.125). n = 7 donors per sex. See Figure S6. (E) *TNF* mRNA expression in infected hMdMs at 6 and 20 hpi, measured by qPCR and normalized to the housekeeping gene *RPS9*. (F) TNF protein concentration in supernatants of uninfected and infected hMdMs measured by LEGENDplex. Values below the detection limit are plotted as LOD*3/4. (G and H) KEGG over-representation analysis of male-specific upregulated (G) and downregulated (H) DEGs. Numbers indicate gene counts; dashed lines indicate adjusted p = 0.05. hMdMs were infected with *M. tuberculosis* H37Rv (MOI 2). (A)–(D), (G) and (H): RNA-seq at 20 hpi, n = 7 female and 7 male donors; effect sizes from paired sleuth models. In (C), significance categories: FDR < 0.05, trend (p < 0.05, FDR ≥ 0.05), not significant. (E): n=6/sex and (F): n = 13/sex; each symbol represents one donor; lines connect values from the same donor / bars indicate median; (two-way ANOVA; *p < 0.05, ***p < 0.001).

This stronger interferon transcriptional response in female macrophages was further supported by a complementary analysis of genes reaching significance in only one sex (Venn analysis), which identified 279 female-specific DEGs (185 up- and 94 downregulated) and 403 male-specific DEGs (195 up- and 208 downregulated) (Fig. 3C, D). KEGG over-representation analysis of the shared upregulated genes was dominated by standard infection signature (Fig. 3E), while the KEGG analysis of the female-specific upregulated genes was dominated by virus infection-associated terms, which largely share interferon-responsive genes, and additionally included antigen processing and presentation (Fig. 3F) and down regulated genes only clustered in the cell cycle pathway (Fig. 3G).

Together, these analyses consistently point to a stronger interferon transcriptional response in female macrophages, evident at the level of interferon target gene expression across multiple approaches.

### Male macrophages show stronger induction of the NF-κB inflammatory transcriptional program

While interferon-related signatures dominated the top 10 KEGG pathways in female macrophages, the top 10 pathways in male macrophages included TNF-α signaling and rheumatoid arthritis–associated pathways (Fig. 4A). The concurrent enrichment of TNF-α signaling and the rheumatoid arthritis pathway points to a strong TNF-associated inflammatory transcriptional program in male macrophages, reflecting activation of macrophage-driven inflammatory and tissue-remodeling pathways (Fig. 4A). The same approach was applied to NF-κB/inflammatory gene sets (Fig. 3B and suppl. Fig. 5). The HALLMARK TNFA/NF-κB gene set (n = 190 genes) did not differ between the sexes (p.adj = 0.73). The KEGG cytokine-cytokine receptor interaction gene set (n = 178 genes) showed a trend towards a stronger response in male macrophages (p = 0.039, p.adj = 0.068), and a curated NF-κB/inflammatory gene set (n = 21 genes) showed a significantly stronger response in male macrophages (p.adj = 0.033). Thus, the male-biased response was most evident within a focused NF-κB gene set and was not consistently observed across the broader TNF/NF-κB program, suggesting a more selective rather than global inflammatory shift. Within this curated set of NF-κB target genes, the sex difference became markedly more pronounced following infection (Fig. 4B). At baseline, the target genes showed mixed directions with no overall sex-specific pattern, whereas following infection, 18 of 21 genes shifted toward higher effect sizes in male donors, with the strongest male-biased effects observed for *IL12B, CSF2, PTGS2, CCL20, CCL4* and *TNF*. To investigate the regulatory basis underlying the NF-κB/TNF response in more detail, TFA was inferred using DoRothEA A/B regulons in the direct female-versus male contrast (sex_in_infected, Fig. 4C). NF-κB family (*RELA, RELB, NFKB1*) showed a trend toward higher inferred activity in male macrophages, although none remained significant after multiple-testing correction. *HIF1A* was the only regulator with significantly higher inferred activity in males (FDR < 0.05), consistent with its established roles in glycolytic reprogramming and inflammatory macrophage activation^44^. Examination of individual *HIF1A* target genes showed no significant overall male bias across the glycolytic target set (71 of 128 targets, binomial p = 0.125) (Fig. 4D). However, several core glycolytic enzymes, including *LDHA, PFKFB3, ALDOA* and *HK2*, showed a clear male bias. Thus, the higher inferred *HIF1A* activity in male macrophages was associated with a selective enrichment of male-biased core glycolytic genes rather than a uniform shift across the *HIF1A* target network.

The stronger NF-κB-weighted inflammatory response identified in male macrophages by bulk RNA-seq was further assessed by measuring *TNF* expression at the transcriptional and protein levels. As shown in Fig. 4E, *TNF* mRNA expression was significantly higher in male than in female macrophages 20 h post-Mtb infection. Consistent with these findings, significantly higher concentrations of TNF protein were detected in the supernatants of *M. tuberculosis* H37Rv-infected male macrophages (Fig. 4F).

The complementary analysis of genes reaching significance in only one sex (Venn analysis) identified more male-specific than female-specific DEGs (403 vs. 279; Fig. 3C), yet the male-specific set showed less functional coherence, with downregulated genes slightly outnumbering upregulated genes (208 vs. 195; Fig. 3D). Male-specific upregulated genes were enriched only for JAK-STAT signaling (8 genes; Fig. 4G). Male-specific downregulated genes were enriched only for pyrimidine metabolism and alanine, aspartate and glutamate metabolism (5 and 4 genes, respectively; Fig. 4H), and all three terms lay close to the significance threshold.

Together, these analyses show that male macrophages mount a selective rather than global NF-κB/TNF-driven inflammatory response to *M. tuberculosis* H37Rv. This was evident from the infection-induced shift of a focused set of NF-κB target genes toward male donors, but not across the broader HALLMARK TNF/NF-κB program, and was validated at the level of *TNF* gene and protein expression.

To confirm that the sex-specific differences did not simply reflect a globally stronger response in one sex, we compared the transcriptome-wide infection response between the sexes. This comparison showed near-identical effect sizes (slope = 0.88, 95% CI 0.86–0.90; paired Wilcoxon on |β| p = 0.55; Fig. 5A), indicating no global amplification of the response in either sex. We next asked whether the differences in inflammatory responses reflected intrinsic differences between male and female macrophages or could instead be explained by differences in bacterial uptake, as a higher bacterial burden could itself drive stronger inflammatory activation. At 4 hpi, the proportion of infected macrophages did not differ between the sexes, and the number of bacteria that were internalized was also comparable (Fig. 5B and C). In addition, bacterial growth was significantly higher at 5 dpi, indicating successful bacterial replication, again with no differences between the sexes (Fig. 5C). Thus, the stronger female interferon response and the male-biased NF-κB/TNF response both arise against a background of comparable infection and comparable overall transcriptional magnitude.

**Figure 5:**
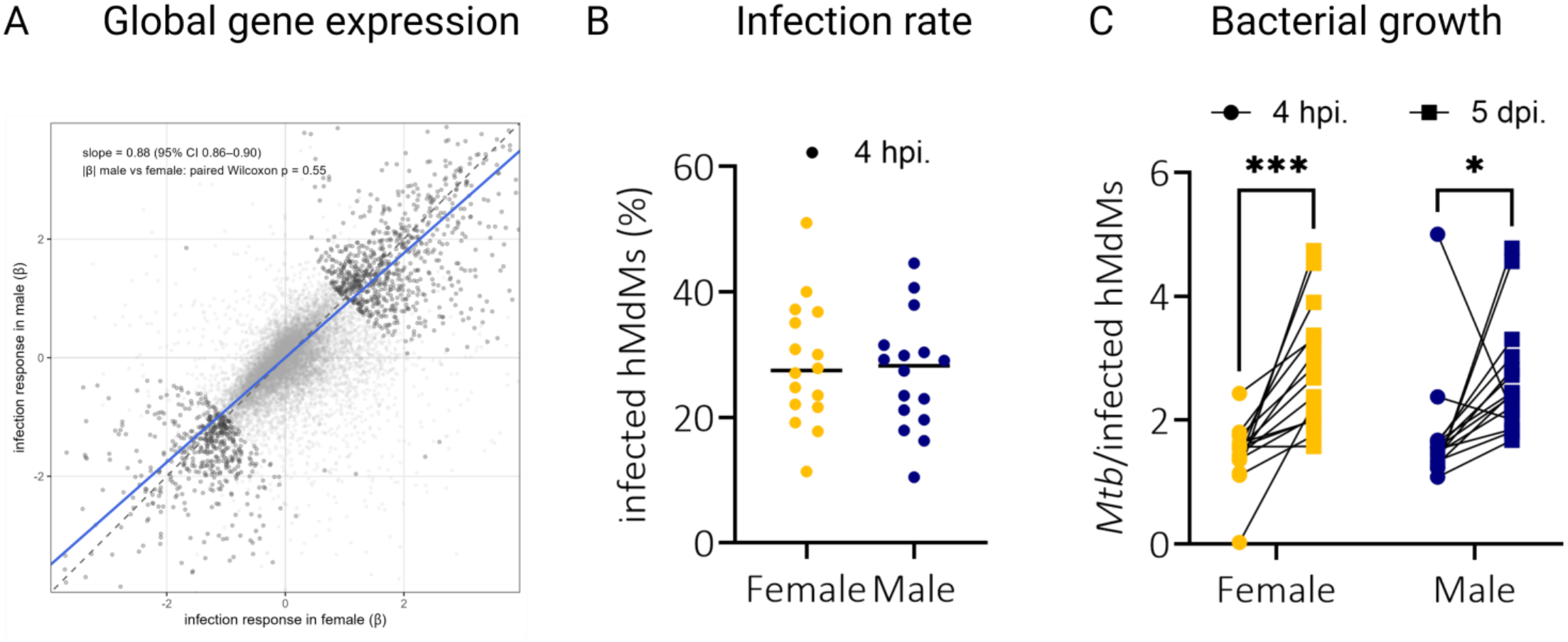
Sex differences are not explained by global response strength or bacterial burden. (A) Transcriptome-wide comparison of infection effect sizes (β) in female (x axis) and male (y axis) hMdMs. Each dot represents one gene; (dark grey, differentially expressed genes (DEGs) in at least one sex). Blue line, linear regression (slope = 0.88, 95% CI 0.86–0.90); dashed line, identity. |β| male versus female, paired Wilcoxon test, p = 0.55. (B) Percentage of infected hMdMs at 4 hpi. (C) Number of *M. tuberculosis* per infected hMdMs at 4 hpi and 5 dpi. RNA-seq at 20 hpi, n = 7 female and 7 male donors; effect sizes from sex-stratified paired sleuth models. (B and C) hMdMs were infected with *M. tuberculosis* H37Rv *dsRED* (MOI 0.5) and analyzed by high-content imaging (Opera Phenix) with downstream software (Harmony); n = 16/sex; each symbol represents one donor. In (B), lines indicate median. In (C), lines connect values from the same donor; (two-way ANOVA *p < 0.05, ***p < 0.001).

## Discussion

Transcriptomic approaches have been widely used to characterize macrophage responses to *M. tuberculosis* H37Rv, ranging from early microarray studies^45,46^ to RNA-seq analyses of monocyte-derived and alveolar macrophages^47,48^, as well as single-cell and dual host–pathogen transcriptomic approaches in infected lung macrophages^49–51^. Collectively, these studies have highlighted prominent inflammatory and interferon-associated transcriptional responses as key features of macrophage activation during *M. tuberculosis* H37Rv infection. However, despite this extensive body of work, potential sex-dependent differences have received little attention. To our knowledge, only one study has specifically investigated the impact of biological sex on the transcriptional response of human macrophages to mycobacterial infection^52^. This exploratory analysis of human monocyte-derived macrophages (hMdMs) from six male and six female donors suggested sex-associated transcriptional differences, with a greater number of infection-responsive genes identified in males than females. However, no significant sex–infection interactions were detected after multiple-testing correction, and the functional enrichment analysis was restricted to shared infection-responsive genes, precluding the identification of sex-specific pathways.

Here, we profiled uninfected and *M. tuberculosis* H37Rv-infected macrophages from seven female and seven male donors 20 hours post-infection with H37Rv. First, we characterized the global macrophage response to infection across all donors, identifying established hallmarks of early macrophage activation: *M. tuberculosis* infection induced a pro-inflammatory transcriptional program in human macrophages, characterized by canonical M1-associated markers and a metabolic shift toward glycolysis with reduced mitochondrial activity. This was accompanied by robust induction of *ACOD1* and transcriptional changes consistent with downstream effects of itaconate, including modulation of inflammatory responses and mitochondrial metabolism. Next, we conducted a sex-stratified analysis to assess potential differences between male and female macrophages. Although no individual genes reached significance after multiple-testing correction, apart from Y-chromosome-linked genes, male and female macrophages exhibited distinct inflammatory transcriptional profiles, with stronger NF-κB/TNF-associated signaling in males and a more pronounced interferon response in females. These differences were consistently reflected across gene set–based effect size comparisons, GSEA, and sex-exclusive DEGs. Such findings are consistent with previous studies demonstrating that sex-associated differences in immune regulation can manifest at the level of coordinated transcriptional programs and signaling networks, rather than being readily apparent from individual differentially expressed genes^14^. Supporting this concept, high-dimensional immune profiling in humans has revealed sex-associated differences in coordinated signaling responses across immune cell populations, even when differences in individual immune parameters were relatively subtle^53^.

Interestingly, a previous transcriptomic study of mycobacteria-infected murine macrophages reported that type I IFN-related pathways were enriched only at high MOIs, whereas TNF-associated pathways were enriched irrespective of the inoculum dose^54^. In our study, however, bacterial uptake and intracellular replication were comparable between male and female macrophages, suggesting that the observed differences in transcriptional profiles primarily reflect sex-dependent differences in host-cell responses rather than differences in bacterial burden.

Sex differences in type I IFN responses are well documented, with females generally exhibiting stronger IFN responses than males^55^. However, much of this evidence derives from studies of plasmacytoid dendritic cells (pDCs), which are major producers of type I IFNs^55–58^. Beyond pDCs, female-biased expression of interferon-stimulated genes has been reported in human monocytes at baseline^43^ and in murine macrophages, where it was further enhanced upon interferon stimulation^14^. Our findings extend these observations to human monocyte-derived macrophages and are consistent with a recent study of human macrophages infected with *Leishmania infantum*, which similarly reported stronger type I interferon-associated responses in female-derived macrophages^59^. Together, these findings suggest that the enhanced interferon response observed in female macrophages may reflect a broader, conserved feature of female myeloid cells rather than a pathogen-specific phenomenon.

In contrast to the enhanced interferon-associated responses observed in female macrophages, we found stronger TNF/NF-κB-associated transcriptional responses in male macrophages following *M. tuberculosis* H37Rv infection, which was further validated at the level of TNF gene and protein expression. This suggests that sex differences in macrophage responses may extend beyond differences in interferon signaling and involve distinct inflammatory activation profiles. In line with our findings, previous studies have reported higher TNF production by male-derived mononuclear cells and monocytes following stimulation with LPS or lipoteichoic acid^60–62^. A pooled analysis of 15 study populations further identified stronger LPS-induced TNF responses in men, although these differences were largely attributable to higher circulating monocyte numbers^63^.

Sex hormones, particularly androgens, have been implicated in the regulation of TNF responses. For instance, testosterone levels have been associated with increased TNF production by stimulated PBMCs^64^. Further evidence for a role of androgens in modulating inflammatory responses comes from recent studies investigating the immunological effects of gender-affirming hormone therapy. Testosterone treatment was shown to enhance monocyte-associated TNF responses and promote TNF/NF-κB signaling, accompanied by increased IL-6 and IL-15 responses and attenuated type I interferon responses. These effects were partly mediated through direct androgen receptor signaling^65^. Collectively, these findings suggest that androgen signaling may contribute to the regulation of TNF responses and potentially underlie some of the sex-dependent differences in innate immune activation.

Although sex hormones were not experimentally manipulated in our *in vitro* model, differences in the hormonal environment of male and female donors may nevertheless have influenced macrophage responses prior to cell isolation. Indeed, sex hormones can shape the functional properties of immune cells, potentially leaving lasting effects on their responses to subsequent stimulation^66,67^. Thus, the sex-dependent differences observed in our macrophages may reflect not only intrinsic cellular differences but also prior exposure to distinct hormonal environments.

Interestingly, we also observed higher inferred HIF1A activity in male macrophages. HIF1A is an important regulator of macrophage inflammatory responses and immunometabolic adaptation, particularly through the promotion of glycolytic metabolism. Notably, TNF/NF-κB signaling can contribute to HIF1A activation, while HIF1A itself regulates inflammatory effector functions in macrophages. In the context of *M. tuberculosis* H37Rv infection, HIF1A has been shown to coordinate inflammatory and metabolic responses required for effective macrophage activation^68^. Thus, the higher inferred HIF1A activity observed in male macrophages may be related to their stronger TNF/NF-κB-associated transcriptional response and could reflect differences in inflammatory and metabolic programming between male and female macrophages.

The observed sex-associated differences involved two major inflammatory pathways with distinct roles in TB. TNF is a central regulator of antimycobacterial immunity, driving macrophage activation, promoting granuloma formation, and maintaining the cellular organization required to contain *M. tuberculosis*. However, this protective function is tightly linked to its inflammatory potential, as excessive or sustained TNF signaling can amplify pulmonary inflammation and contribute to tissue destruction^69^. Similarly, type I IFN signaling exerts context-dependent effects on antimycobacterial immunity. While sustained type I IFN signaling has been strongly associated with active TB, as reflected by prominent type I IFN-inducible gene signatures in the peripheral blood of patients with active disease, it has also been implicated in impaired bacterial control, partly through suppression of IL-1-mediated host defense and modulation of IFN-γ-dependent responses^70^. Conversely, beneficial effects of type I IFNs on antimycobacterial macrophage functions have also been demonstrated in murine models, highlighting the context-dependent nature of type I IFN responses during TB. Notably, however, evidence for such protective effects in human macrophages remains limited, highlighting potential species-specific differences in type I IFN-mediated regulation of host defense. Interestingly, the concurrent enrichment of type I and type II IFN signatures in female macrophages suggests that these pathways may coexist as components of a broader inflammatory response rather than necessarily acting in opposition. Thus, the enhanced type I IFN-associated responses in female macrophages and the stronger TNF-associated responses in male macrophages may reflect distinct inflammatory programs, neither of which can be considered inherently beneficial or detrimental without considering their magnitude, duration and functional context.

Taken together, our findings establish that human male and female macrophages mount distinct inflammatory responses to *M. tuberculosis* H37Rv, despite comparable bacterial uptake and intracellular growth. Rather than reflecting differences in the overall magnitude of the response, these sex-dependent differences involve distinct patterns of immune activation, with potentially different implications for antimicrobial defense and the regulation of pulmonary inflammation. By identifying divergent interferon- and TNF-associated programs in human macrophages, our study provides new insight into the cellular basis of sex differences in innate immunity to *M. tuberculosis*. These findings highlight the importance of considering biological sex when investigating host–pathogen interactions and provide a basis for future studies to determine how sex-specific macrophage responses contribute to differences in TB susceptibility, disease progression and pulmonary pathology *in vivo*.

## Acknowledgments

We would like to thank Gareth Prosser and Norbert Reiling for providing the *M. tuberculosis* dsRed strain, and Silvia Maass and Svenja Goldenbaum for culturing the *M. tuberculosis* strains; Sebastian Kühn and Christian Conze from the Microscopy Core unit at the Leibniz Institute of Virology for their excellent technical support with high-content imaging; Maja Mundzeck and Larissa Mohr from the NGS Unit at the Research Center Borstel for performing the sequencing; and Martina Hein and Jochen Behrends from the Fluorescence Cytometry Core Unit at the Research Center Borstel for their support with the LEGENDplex analysis. Furthermore, we thank Karoline I. Gaede and the BMB Nord team for their valuable support during the preparation of the ethics application and for advice on ethical matters, as well as all blood donors from the Research Center Borstel for their contribution. This work was supported by the Leibniz Center Infection (LCI).

## Author contributions

Conceptualization, B.E.S., H.L., and L.B.; Methodology, B.E.S., I.W., H.L., H.F., S.N., and L.B.; Investigation, L.B., A.B., L.E., and L.v.B.; Formal Analysis, L.B., I.W., C.U., and H.F.; Visualization, L.B. and B.E.S., with support from I.W.; Resources, S.N., and B.E.S.; Writing – Original Draft, B.E.S., L.B., and I.W.; Writing – Review & Editing, B.E.S., L.B., I.W., H.L., H.F., S.N., C.U.; Supervision, B.E.S. and H.L.; Funding Acquisition, H.L., and B.E.S..

## Additional information

Correspondence to B.E.S.

## References

1. WHO (2025). Global tuberculosis report 2025. World Health Organization.

2. Russell, D.G., Simwela, N.V., Mattila, J.T., Flynn, J., Mwandumba, H.C., and Pisu, D. (2025). How macrophage heterogeneity affects tuberculosis disease and therapy. Nat Rev Immunol 25, 370–384. 10.1038/s41577-024-01124-3.

3. Ahmad, F., Rani, A., Alam, A., Zarin, S., Pandey, S., Singh, H., Hasnain, S.E., and Ehtesham, N.Z. (2022). Macrophage: A Cell With Many Faces and Functions in Tuberculosis. Frontiers in immunology 13, 747799. 10.3389/fimmu.2022.747799.

4. Khan, A., Singh, V.K., Hunter, R.L., and Jagannath, C. (2019). Macrophage heterogeneity and plasticity in tuberculosis. J Leukoc Biol 106, 275–282. 10.1002/JLB.MR0318-095RR.

5. Benoit, M., Desnues, B., and Mege, J.L. (2008). Macrophage polarization in bacterial infections. J Immunol 181, 3733–3739. 10.4049/jimmunol.181.6.3733.

6. Biswas, S.K., Chittezhath, M., Shalova, I.N., and Lim, J.Y. (2012). Macrophage polarization and plasticity in health and disease. Immunol Res 53, 11–24. 10.1007/s12026-012-8291-9.

7. Klein, S.L., and Flanagan, K.L. (2016). Sex differences in immune responses. Nature reviews. Immunology 16, 626–638. 10.1038/nri.2016.90.

8. Enright, S., and Werstuck, G.H. (2024). Investigating the Effects of Sex Hormones on Macrophage Polarization. Int J Mol Sci 25. 10.3390/ijms25020951.

9. Deny, M., Arroba Nunez, L.A., Romano, M., Denis, O., Casimir, G., and Chamekh, M. (2022). Sex difference in innate inflammatory response and macrophage polarization in Streptococcus agalactiae-induced pneumonia and potential role of microRNA-223-3p. Scientific reports 12, 17126. 10.1038/s41598-022-21587-5.

10. McGill, C.J., White, O.S., Lu, R.J., Sampathkumar, N.K., and Benayoun, B.A. (2025). Sex-dimorphic gene regulation in murine macrophages across niches. Immunol Cell Biol 103, 563–577. 10.1111/imcb.70030.

11. Chaulagain, S., Liu, J.A., McCombs, J.E., and Klein, S.L. (2026). Sex differences in immune responses to viruses, bacteria and vaccines. Nat Immunol 27, 660–673. 10.1038/s41590-026-02470-1.

12. Scotland, R.S., Stables, M.J., Madalli, S., Watson, P., and Gilroy, D.W. (2011). Sex differences in resident immune cell phenotype underlie more efficient acute inflammatory responses in female mice. Blood 118, 5918–5927. 10.1182/blood-2011-03-340281.

13. Dias, S.P., Brouwer, M.C., and van de Beek, D. (2022). Sex and Gender Differences in Bacterial Infections. Infect Immun 90, e0028322. 10.1128/iai.00283-22.

14. Gal-Oz, S.T., Maier, B., Yoshida, H., Seddu, K., Elbaz, N., Czysz, C., Zuk, O., Stranger, B.E., Ner-Gaon, H., and Shay, T. (2019). ImmGen report: sexual dimorphism in the immune system transcriptome. Nat Commun 10, 4295. 10.1038/s41467-019-12348-6.

15. Hertz, D., and Schneider, B. (2019). Sex differences in tuberculosis. Seminars in immunopathology 41, 225–237. 10.1007/s00281-018-0725-6.

16. Collaborators, G.B.D.T. (2022). Global, regional, and national sex differences in the global burden of tuberculosis by HIV status, 1990-2019: results from the Global Burden of Disease Study 2019. The Lancet. Infectious diseases *22*, 222–241. 10.1016/S1473-3099(21)00449-7.

17. WHO (2021). National tuberculosis prevalence surveys 2007–2016. Geneva: World Health Organization; 2021 (https://iris.who.int/handle/10665/341072). Licence: CC BY-NC-SA 3.0 IGO.

18. WHO (2026). Global tuberculosis report 2026. Geneva: World Health Organization; 2026. Licence: CC BY-NC-SA 3.0 IGO.

19. Guerra-Silveira, F., and Abad-Franch, F. (2013). Sex bias in infectious disease epidemiology: patterns and processes. PLoS One 8, e62390. 10.1371/journal.pone.0062390.

20. Yen, Y.F., Hu, H.Y., Lee, Y.L., Ku, P.W., Ko, M.C., Chuang, P.H., Lai, Y.J., and Chu, D. (2018). Sexual inequality in incident tuberculosis: a cohort study in Taiwan. BMJ Open 8, e020142. 10.1136/bmjopen-2017-020142.

21. Lansang, M.A.D., Alejandria, M.M., Law, I., Juban, N.R., Amarillo, M.L.E., Sison, O.T., Cruz, J.R.B., Ang, C.F., Buensalido, J.A.L., Canal, J.P.A., et al. (2021). High TB burden and low notification rates in the Philippines: The 2016 national TB prevalence survey. PLoS One 16, e0252240. 10.1371/journal.pone.0252240.

22. Boum, Y., 2nd, Atwine, D., Orikiriza, P., Assimwe, J., Page, A.L., Mwanga-Amumpaire, J., and Bonnet, M. (2014). Male Gender is independently associated with pulmonary tuberculosis among sputum and non-sputum producers people with presumptive tuberculosis in Southwestern Uganda. BMC Infect Dis *14*, 638. 10.1186/s12879-014-0638-5.

23. Bini, E.I., Mata Espinosa, D., Marquina Castillo, B., Barrios Payan, J., Colucci, D., Cruz, A.F., Zatarain, Z.L., Alfonseca, E., Pardo, M.R., Bottasso, O., and Hernandez Pando, R. (2014). The influence of sex steroid hormones in the immunopathology of experimental pulmonary tuberculosis. PloS one 9, e93831. 10.1371/journal.pone.0093831.

24. Dibbern, J., Eggers, L., and Schneider, B.E. (2017). Sex differences in the C57BL/6 model of Mycobacterium tuberculosis infection. Sci Rep 7, 10957. 10.1038/s41598-017-11438-z.

25. Gupta, M., Srikrishna, G., Klein, S.L., and Bishai, W.R. (2022). Genetic and hormonal mechanisms underlying sex-specific immune responses in tuberculosis. Trends in immunology 43, 640–656. 10.1016/j.it.2022.06.004.

26. Dhanyalayam, D., Thangavel, H., Lizardo, K., Desai, J.V., and Nagajyothi, J.F. (2025). Sex-specific transcriptional regulation in lung macrophages during sub-acute Mycobacterium tuberculosis infection. Microbiol Spectr 13, e0179025. 10.1128/spectrum.01790-25.

27. Bray, N.L., Pimentel, H., Melsted, P., and Pachter, L. (2016). Erratum: Near-optimal probabilistic RNA-seq quantification. Nat Biotechnol 34, 888. 10.1038/nbt0816-888d.

28. Pimentel, H., Bray, N.L., Puente, S., Melsted, P., and Pachter, L. (2017). Differential analysis of RNA-seq incorporating quantification uncertainty. Nat Methods 14, 687–690. 10.1038/nmeth.4324.

29. Ewels, P., Magnusson, M., Lundin, S., and Kaller, M. (2016). MultiQC: summarize analysis results for multiple tools and samples in a single report. Bioinformatics 32, 3047–3048. 10.1093/bioinformatics/btw354.

30. Tarca, A.L., Draghici, S., Khatri, P., Hassan, S.S., Mittal, P., Kim, J.S., Kim, C.J., Kusanovic, J.P., and Romero, R. (2009). A novel signaling pathway impact analysis. Bioinformatics 25, 75–82. 10.1093/bioinformatics/btn577.

31. Kanehisa, M., and Goto, S. (2000). KEGG: kyoto encyclopedia of genes and genomes. Nucleic Acids Res 28, 27–30. 10.1093/nar/28.1.27.

32. Jassal, B., Matthews, L., Viteri, G., Gong, C., Lorente, P., Fabregat, A., Sidiropoulos, K., Cook, J., Gillespie, M., Haw, R., et al. (2020). The reactome pathway knowledgebase. Nucleic Acids Res 48, D498–D503. 10.1093/nar/gkz1031.

33. Klopfenstein, D.V., Zhang, L., Pedersen, B.S., Ramirez, F., Warwick Vesztrocy, A., Naldi, A., Mungall, C.J., Yunes, J.M., Botvinnik, O., Weigel, M., et al. (2018). GOATOOLS: A Python library for Gene Ontology analyses. Sci Rep 8, 10872. 10.1038/s41598-018-28948-z.

34. Foroutan, M., Bhuva, D.D., Lyu, R., Horan, K., Cursons, J., and Davis, M.J. (2018). Single sample scoring of molecular phenotypes. BMC Bioinformatics 19, 404. 10.1186/s12859-018-2435-4.

35. Liberzon, A., Birger, C., Thorvaldsdottir, H., Ghandi, M., Mesirov, J.P., and Tamayo, P. (2015). The Molecular Signatures Database (MSigDB) hallmark gene set collection. Cell Syst 1, 417–425. 10.1016/j.cels.2015.12.004.

36. Subramanian, A., Tamayo, P., Mootha, V.K., Mukherjee, S., Ebert, B.L., Gillette, M.A., Paulovich, A., Pomeroy, S.L., Golub, T.R., Lander, E.S., and Mesirov, J.P. (2005). Gene set enrichment analysis: a knowledge-based approach for interpreting genome-wide expression profiles. Proc Natl Acad Sci U S A 102, 15545–15550. 10.1073/pnas.0506580102.

37. Domingo-Gonzalez, R., Prince, O., Cooper, A., and Khader, S.A. (2016). Cytokines and Chemokines in Mycobacterium tuberculosis Infection. Microbiol Spectr 4. 10.1128/microbiolspec.TBTB2-0018-2016.

38. Garcia-Alonso, L., Holland, C.H., Ibrahim, M.M., Turei, D., and Saez-Rodriguez, J. (2021). Corrigendum: Benchmark and integration of resources for the estimation of human transcription factor activities. Genome Res 31, 745. 10.1101/gr.275408.121.

39. Badia, I.M.P., Velez Santiago, J., Braunger, J., Geiss, C., Dimitrov, D., Muller-Dott, S., Taus, P., Dugourd, A., Holland, C.H., Ramirez Flores, R.O., and Saez-Rodriguez, J. (2022). decoupleR: ensemble of computational methods to infer biological activities from omics data. Bioinform Adv 2, vbac016. 10.1093/bioadv/vbac016.

40. Fehling, H., Niss, H., Bea, A., Kottmayr, N., Brinker, C., Hoenow, S., Sellau, J., Gilberger, T.W., Ting, F., Landschulze, D., et al. (2021). High Content Analysis of Macrophage-Targeting EhPIb-Compounds against Cutaneous and Visceral Leishmania Species. Microorganisms 9. 10.3390/microorganisms9020422.

41. Stei, F., McCaffrey, E.F., Zessin, B., Pioch, J., Simm, S., Stubbe, B., Ewert, R., Verreck, F., Schneider, B.E., Dorhoi, A., et al. (2026). Species-specific iNOS expression distinguishes epithelial and myeloid IFNgamma responses in tuberculosis. Am J Respir Cell Mol Biol. 10.1093/ajrcmb/aanag166.

42. Kilinc, G., van den Biggelaar, R., Ottenhoff, T.H.M., Mei, L.H., and Saris, A. (2026). Comparative Transcriptomic Analysis of Human Macrophages During Mycobacterium avium Versus Mycobacterium tuberculosis Infection. Mol Microbiol 125, 185–202. 10.1111/mmi.70045.

43. So, J., Tai, A.K., Lichtenstein, A.H., Wu, D., and Lamon-Fava, S. (2021). Sexual dimorphism of monocyte transcriptome in individuals with chronic low-grade inflammation. Biol Sex Differ 12, 43. 10.1186/s13293-021-00387-y.

44. Li, C., Wang, J., Xu, J.F., Pi, J., and Zheng, B. (2024). Roles of HIF-1alpha signaling in Mycobacterium tuberculosis infection: New targets for anti-TB therapeutics? Biochem Biophys Res Commun 711, 149920. 10.1016/j.bbrc.2024.149920.

45. Ehrt, S., Schnappinger, D., Bekiranov, S., Drenkow, J., Shi, S., Gingeras, T.R., Gaasterland, T., Schoolnik, G., and Nathan, C. (2001). Reprogramming of the macrophage transcriptome in response to interferon-gamma and Mycobacterium tuberculosis: signaling roles of nitric oxide synthase-2 and phagocyte oxidase. J Exp Med 194, 1123– 1140. 10.1084/jem.194.8.1123.

46. Nau, G.J., Richmond, J.F., Schlesinger, A., Jennings, E.G., Lander, E.S., and Young, R.A. (2002). Human macrophage activation programs induced by bacterial pathogens. Proc Natl Acad Sci U S A 99, 1503–1508. 10.1073/pnas.022649799.

47. Blischak, J.D., Tailleux, L., Mitrano, A., Barreiro, L.B., and Gilad, Y. (2015). Mycobacterial infection induces a specific human innate immune response. Sci Rep 5, 16882. 10.1038/srep16882.

48. Papp, A.C., Azad, A.K., Pietrzak, M., Williams, A., Handelman, S.K., Igo, R.P., Jr., Stein, C.M., Hartmann, K., Schlesinger, L.S., and Sadee, W. (2018). AmpliSeq transcriptome analysis of human alveolar and monocyte-derived macrophages over time in response to Mycobacterium tuberculosis infection. PLoS One 13, e0198221. 10.1371/journal.pone.0198221.

49. Rothchild, A.C., Olson, G.S., Nemeth, J., Amon, L.M., Mai, D., Gold, E.S., Diercks, A.H., and Aderem, A. (2019). Alveolar macrophages generate a noncanonical NRF2-driven transcriptional response to Mycobacterium tuberculosis in vivo. Sci Immunol 4. 10.1126/sciimmunol.aaw6693.

50. Pisu, D., Huang, L., Grenier, J.K., and Russell, D.G. (2020). Dual RNA-Seq of Mtb-Infected Macrophages In Vivo Reveals Ontologically Distinct Host-Pathogen Interactions. Cell Rep 30, 335–350 e334. 10.1016/j.celrep.2019.12.033.

51. Pisu, D., Huang, L., Narang, V., Theriault, M., Le-Bury, G., Lee, B., Lakudzala, A.E., Mzinza, D.T., Mhango, D.V., Mitini-Nkhoma, S.C., et al. (2021). Single cell analysis of M. tuberculosis phenotype and macrophage lineages in the infected lung. J Exp Med 218. 10.1084/jem.20210615.

52. Adu-Amankwaah, F., Dakurah, O.B., Bubb, K., and Baker, B. (2026). Exploratory transcriptomic analysis of sex-and ethnicity-associated patterns in human macrophage responses to mycobacterial infection. Infect Genet Evol 144, 106013. 10.1016/j.meegid.2026.106013.

53. Fragiadakis, G.K., Bjornson-Hooper, Z.B., Madhireddy, D., Sachs, K., Chen, H., McIlwain, D.R., Spitzer, M.H., Bendall, S.C., and Nolan, G.P. (2022). Variation of Immune Cell Responses in Humans Reveals Sex-Specific Coordinated Signaling Across Cell Types. Front Immunol 13, 867016. 10.3389/fimmu.2022.867016.

54. Ding, Y., Bei, C., Xue, Q., Niu, L., Tong, J., Chen, Y., Takiff, H.E., Gao, Q., and Yan, B. (2023). Transcriptomic Analysis of Mycobacterial Infected Macrophages Reveals a High MOI Specific Type I IFN Signaling. Infect Immun 91, e0015523. 10.1128/iai.00155-23.

55. Pujantell, M., and Altfeld, M. (2022). Consequences of sex differences in Type I IFN responses for the regulation of antiviral immunity. Front Immunol 13, 986840. 10.3389/fimmu.2022.986840.

56. Berghofer, B., Frommer, T., Haley, G., Fink, L., Bein, G., and Hackstein, H. (2006). TLR7 ligands induce higher IFN-alpha production in females. J Immunol 177, 2088–2096. 10.4049/jimmunol.177.4.2088.

57. Laffont, S., Rouquie, N., Azar, P., Seillet, C., Plumas, J., Aspord, C., and Guery, J.C. (2014). X-Chromosome complement and estrogen receptor signaling independently contribute to the enhanced TLR7-mediated IFN-alpha production of plasmacytoid dendritic cells from women. J Immunol 193, 5444–5452. 10.4049/jimmunol.1303400.

58. Griesbeck, M., Ziegler, S., Laffont, S., Smith, N., Chauveau, L., Tomezsko, P., Sharei, A., Kourjian, G., Porichis, F., Hart, M., et al. (2015). Sex Differences in Plasmacytoid Dendritic Cell Levels of IRF5 Drive Higher IFN-alpha Production in Women. Journal of immunology 195, 5327–5336. 10.4049/jimmunol.1501684.

59. Bea, A., Fehling, H., Hausmann, F., Habib, F.M., Lutkemeyer, M., Buer, L., Schafer, C., Hansen, C.S., Honecker, B., Bonn, S., et al. (2025). Transcriptome profiling of L. infantum-infected human macrophages reveals sex-specific type I interferon induction. PLoS Pathog 21, e1013427. 10.1371/journal.ppat.1013427.

60. Campesi, I., Montella, A., and Franconi, F. (2022). Human monocytes respond to lipopolysaccharide (LPS) stimulation in a sex-dependent manner. J Cell Physiol 237, 580–588. 10.1002/jcp.30503.

61. Temple, S.E., Pham, K., Glendenning, P., Phillips, M., and Waterer, G.W. (2008). Endotoxin induced TNF and IL-10 mRNA production is higher in male than female donors: correlation with elevated expression of TLR4. Cell Immunol 251, 69–71. 10.1016/j.cellimm.2008.04.013.

62. Aulock, S.V., Deininger, S., Draing, C., Gueinzius, K., Dehus, O., and Hermann, C. (2006). Gender difference in cytokine secretion on immune stimulation with LPS and LTA. Journal of interferon & cytokine research : the official journal of the International Society for Interferon and Cytokine Research 26, 887–892. 10.1089/jir.2006.26.887.

63. Beenakker, K.G.M., Westendorp, R.G.J., de Craen, A.J.M., Chen, S., Raz, Y., Ballieux, B., Nelissen, R., Later, A.F.L., Huizinga, T.W., Slagboom, P.E., et al. (2020). Men Have a Stronger Monocyte-Derived Cytokine Production Response upon Stimulation with the Gram-Negative Stimulus Lipopolysaccharide than Women: A Pooled Analysis Including 15 Study Populations. J Innate Immun *12*, 142–153. 10.1159/000499840.

64. Sellau, J., Groneberg, M., Fehling, H., Thye, T., Hoenow, S., Marggraff, C., Weskamm, M., Hansen, C., Stanelle-Bertram, S., Kuehl, S., et al. (2020). Androgens predispose males to monocyte-mediated immunopathology by inducing the expression of leukocyte recruitment factor CXCL1. Nature communications 11, 3459. 10.1038/s41467-020-17260-y.

65. Lakshmikanth, T., Consiglio, C., Sardh, F., Forlin, R., Wang, J., Tan, Z., Barcenilla, H., Rodriguez, L., Sugrue, J., Noori, P., et al. (2024). Immune system adaptation during gender-affirming testosterone treatment. Nature 633, 155–164. 10.1038/s41586-024-07789-z.

66. Escriva-Font, J., Cao, T., and Consiglio, C.R. (2025). Decoding sex differences in human immunity through systems immunology. Oxf Open Immunol 6, iqaf006. 10.1093/oxfimm/iqaf006.

67. Shepherd, R., Cheung, A.S., Pang, K., Saffery, R., and Novakovic, B. (2020). Sexual Dimorphism in Innate Immunity: The Role of Sex Hormones and Epigenetics. Frontiers in immunology 11, 604000. 10.3389/fimmu.2020.604000.

68. Braverman, J., Sogi, K.M., Benjamin, D., Nomura, D.K., and Stanley, S.A. (2016). HIF-1alpha Is an Essential Mediator of IFN-gamma-Dependent Immunity to Mycobacterium tuberculosis. Journal of immunology 197, 1287–1297. 10.4049/jimmunol.1600266.

69. Yuk, J.M., Kim, J.K., Kim, I.S., and Jo, E.K. (2024). TNF in Human Tuberculosis: A Double-Edged Sword. Immune Netw 24, e4. 10.4110/in.2024.24.e4.

70. Moreira-Teixeira, L., Mayer-Barber, K., Sher, A., and O’Garra, A. (2018). Type I interferons in tuberculosis: Foe and occasionally friend. The Journal of experimental medicine 215, 1273–1285. 10.1084/jem.20180325.

