## Supplemental Figures for "Sex modulates the transcriptomic response of human monocyte-derived macrophages to *Mycobacterium tuberculosis*"

# S1

#### A Unsupervised hierarchical clustering

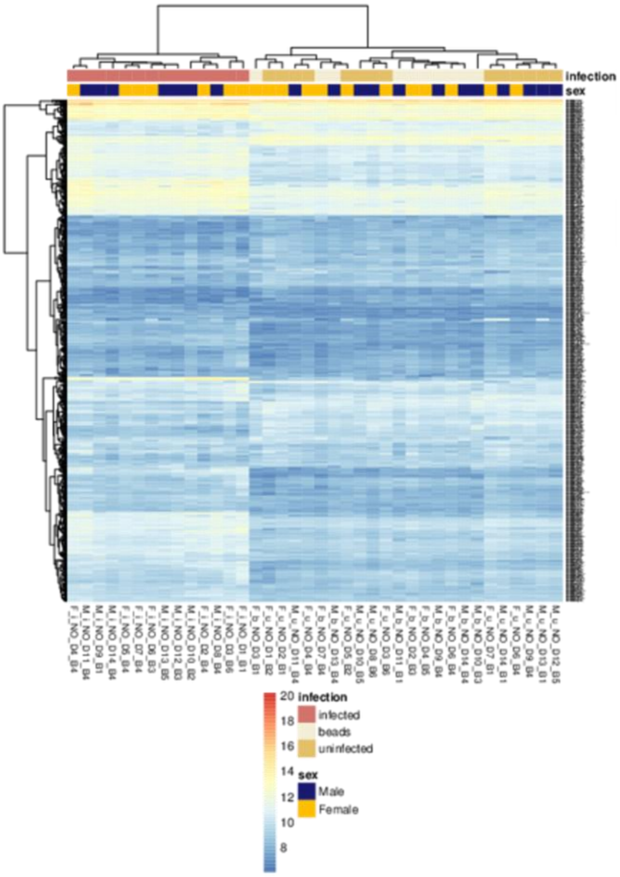


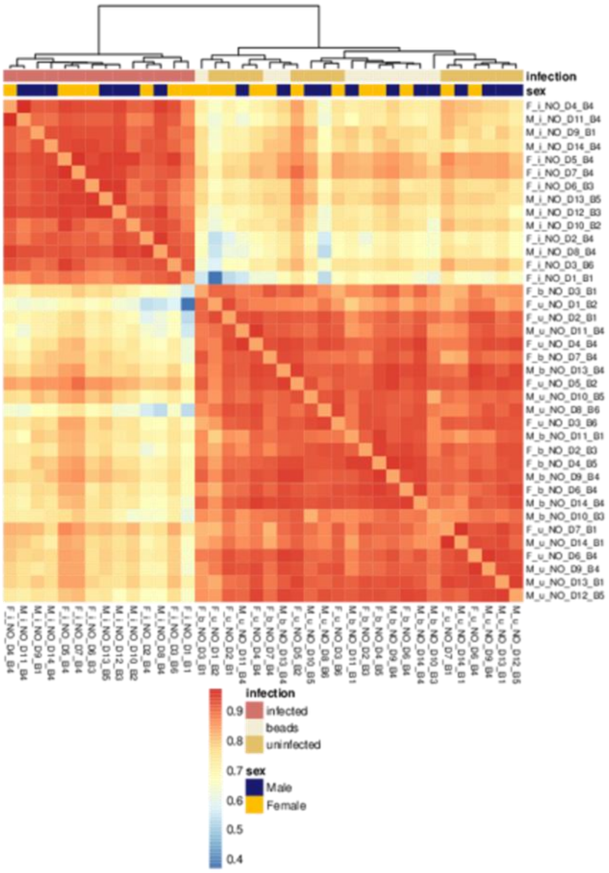


#### B DEG analysis

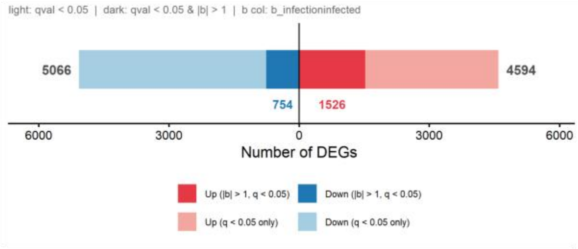


#### C *M. tuberculosis* specific gene expression

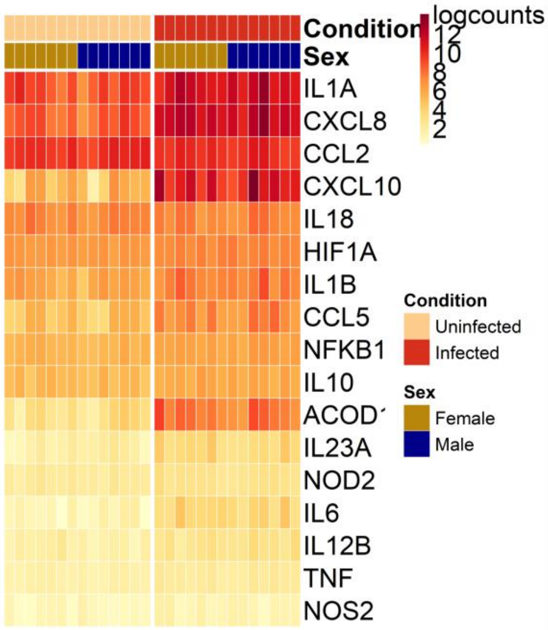

**Figure S1. Infection response of human macrophages, related to Figure 1**

(A) Unsupervised hierarchical clustering of the 1,000 most variable genes, shown as a heatmap of normalized expression after correction for donor differences (log2 scale; left) and as sample-to-sample Pearson correlations (right), with samples annotated by infection status (infected, bead-treated, uninfected) and sex (male, female).

(B) Number of DEGs upon *M. tuberculosis* infection. Light bars, all genes with $q < 0.05$; dark bars, genes with $q < 0.05$ and $|\beta| > 1$.

(C) Expression (logouts) of established *M. tuberculosis* -macrophage signature genes in uninfected and infected hMdMs. Columns represent individual samples, annotated by condition and donor sex.

$n = 14$ donors (7 female, 7 male); *M. tuberculosis* H37Rv, MOI 2, 20 hpi. $\beta$ and $q$ from a paired sleuth model.

S2

### Gene expression of metabolic GO terms

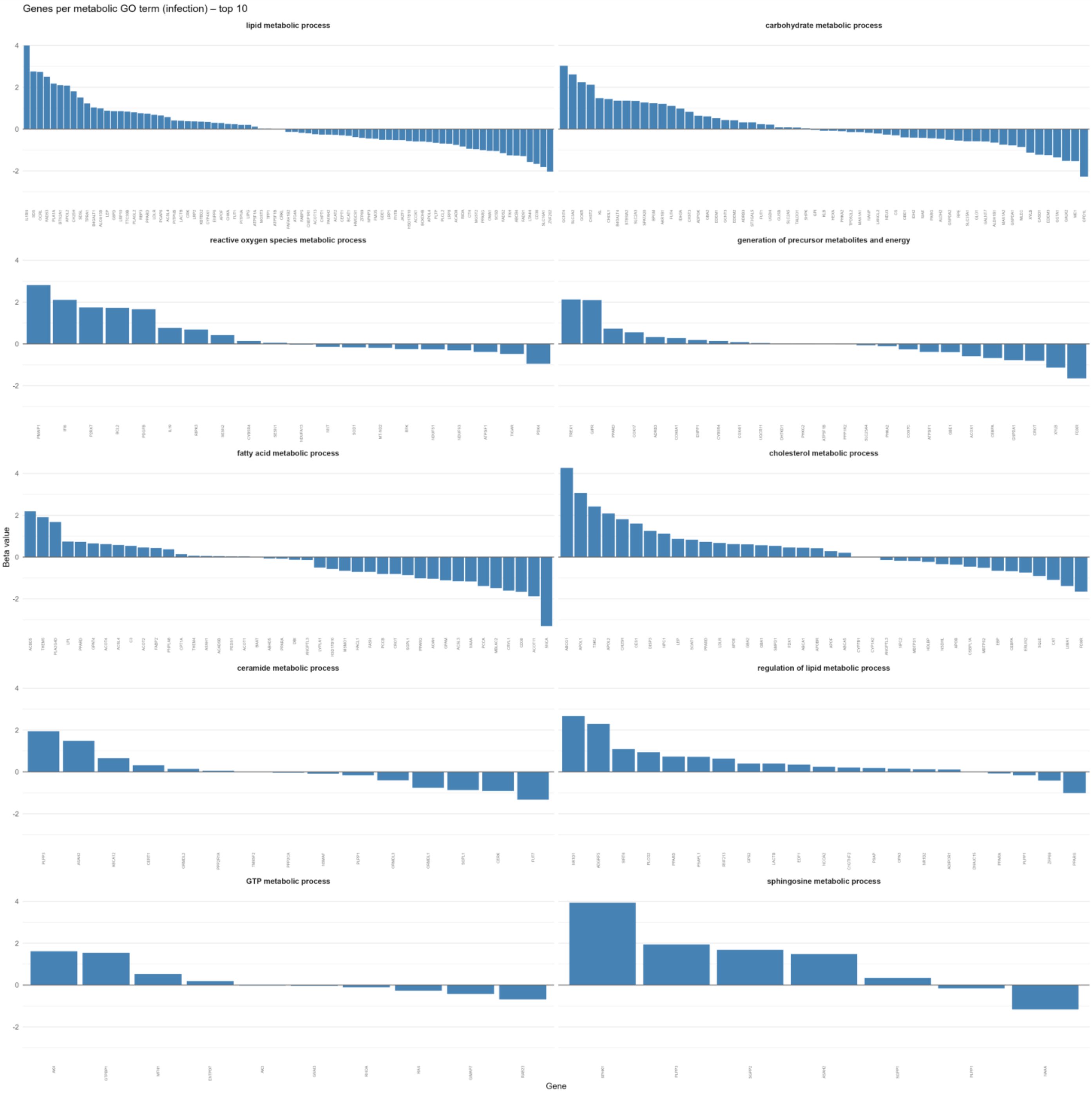


**Figure S2. Infection-induced expression changes of genes in metabolic GO terms, related to Figure 2**

Infection effect sizes (β) of individual genes within the top 10 enriched metabolic GO biological process terms shown in Figure 2A. Genes are ordered by β.

S3

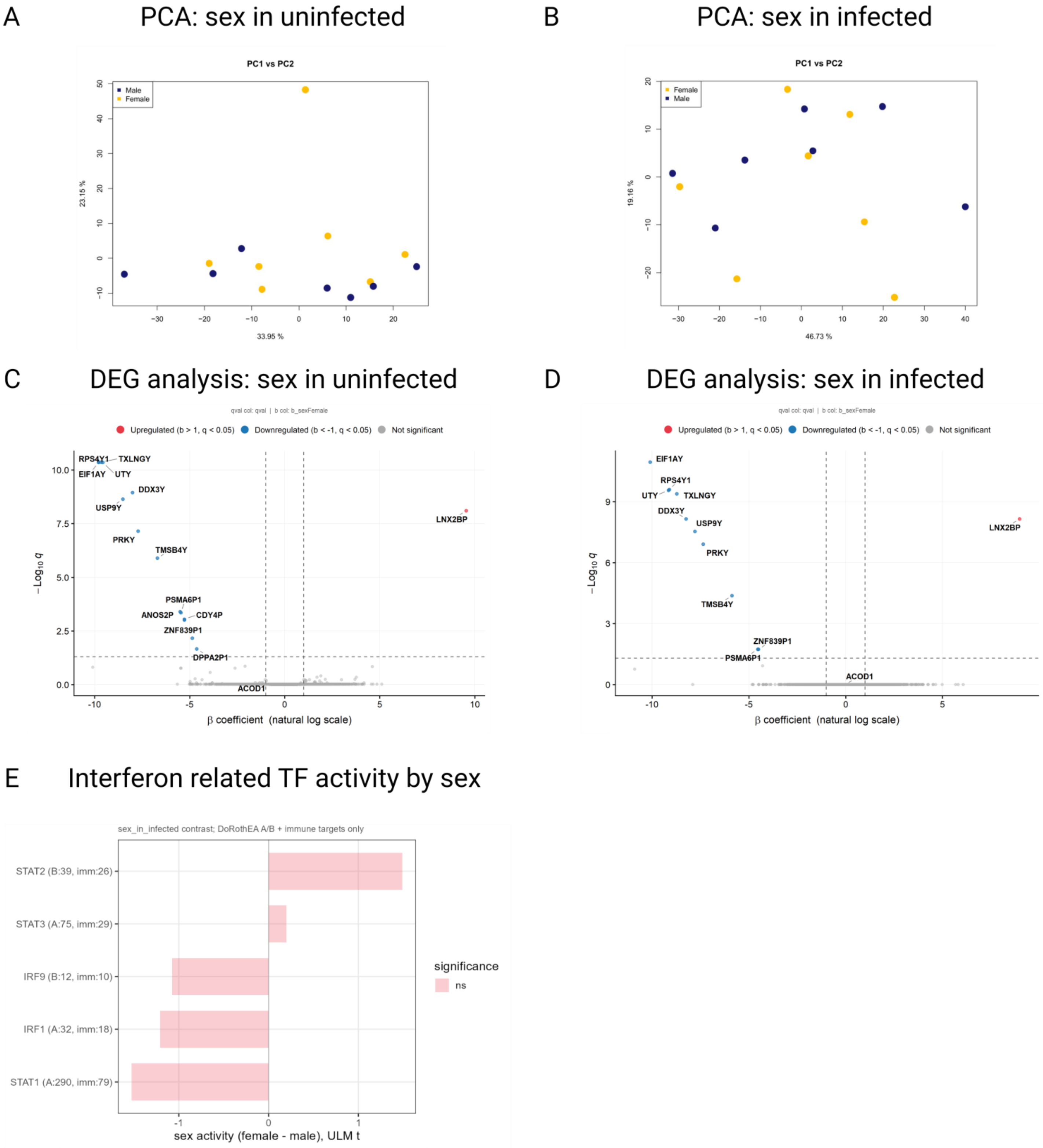


**Figure S3. Direct sex comparisons, related to Figures 3 and 4**

(A and B) PCA of uninfected (A) and infected (B) hMdMs colored by donor sex; female yellow, male blue

(C and D) Volcano plots of the sex contrast in uninfected (C) and infected (D) hMdMs. Positive $\beta$, higher expression in females; negative $\beta$, higher expression in males. Red, $\beta > 1$ and $q < 0.05$; blue, $\beta < -1$ and $q < 0.05$; grey, not significant.

(E) Sex differences in inferred activity of interferon-associated transcription factors in infected hMdMs (ULM, DoRothEA A/B regulons restricted to immune targets). Positive values indicate higher activity in females; all differences are not significant.

$n = 7$ female and 7 male donors.

S4

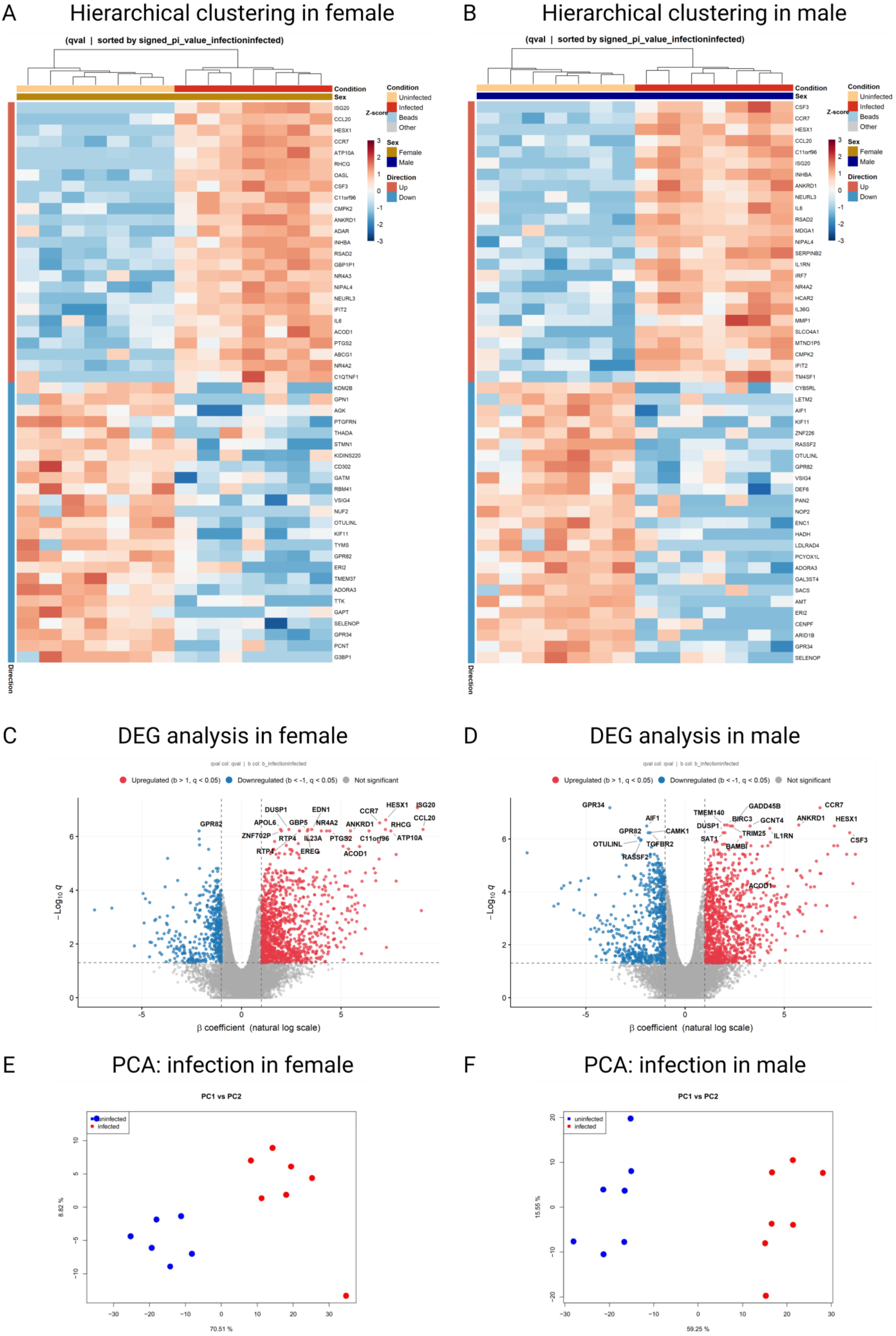

A
Hierarchical clustering in female
(qval | sorted by signed_pi_value_infectioninfected)
Condition
Sex
ISG20
CCL20
HESX1
CCR7
ATP10A
RHCG
OASL
CSF3
C11orf96
CMPK2
ANKRD1
ADAR
INHBA
RSAD2
GBP1P1
NR4A3
NIPAL4
NEURL3
IFIT2
IL6
ACOD1
PTGS2
ABCG1
NR4A2
C1QTNF1
KDM2B
GPN1
AGK
PTGFRN
THADA
STMN1
KIDINS220
CD302
GATM
RBM41
VSIG4
NUF2
OTULINL
KIF11
TYMS
GPR82
ERI2
TMEM37
ADORA3
TTK
GAPT
SELENOP
GPR34
PCNT
G3BP1
Direction
Z-score
3
2
1
0
-1
-2
-3
Condition
Uninfected
Infected
Beads
Other
Sex
Female
Male
Direction
Up
Down
B
Hierarchical clustering in male
(qval | sorted by signed_pi_value_infectioninfected)
Condition
Sex
CSF3
CCR7
HESX1
CCL20
C11orf96
ISG20
INHBA
ANKRD1
NEURL3
IL6
RSAD2
MDGA1
NIPAL4
SERPINB2
IL1RN
IRF7
NR4A2
HCAR2
IL36G
MMP1
SLCO4A1
MTND1P5
CMPK2
IFIT2
TM4SF1
CYB5RL
LETM2
AIF1
KIF11
ZNF226
RASSF2
OTULINL
GPR82
VSIG4
DEF6
PAN2
NOP2
ENC1
HADH
LDLRAD4
PCYOX1L
ADORA3
GAL3ST4
SACS
AMT
ERI2
CENPF
ARID1B
GPR34
SELENOP
Direction
Z-score
3
2
1
0
-1
-2
-3
Condition
Uninfected
Infected
Beads
Other
Sex
Female
Male
Direction
Up
Down
C
DEG analysis in female
qval col: qval | b col: b_infectioninfected
Upregulated (b > 1, q < 0.05)
Downregulated (b < -1, q < 0.05)
Not significant
GPR82
DUSP1
EDN1
APOL6
GBP5
NR4A2
ZNF702P
RTP4
IL23A
PTGS2
RTP4
EREG
ACOD1
ANKRD1
C11orf96
CCR7
HESX1
ISG20
CCL20
RHCG
ATP10A
$-Log_{10}\ q$
0
2
4
6
-5
0
5
β coefficient (natural log scale)
D
DEG analysis in male
qval col: qval | b col: b_infectioninfected
Upregulated (b > 1, q < 0.05)
Downregulated (b < -1, q < 0.05)
Not significant
GPR34
AIF1
GPR82
CAMK1
OTULINL
TGFBR2
RASSF2
TMEM140
GADD45B
BIRC3
GCNT4
DUSP1
TRIM25
SAT1
IL1RN
BAMBI
ACOD1
ANKRD1
CCR7
HESX1
CSF3
$-Log_{10}\ q$
0
2
4
6
-5
0
5
β coefficient (natural log scale)
E
PCA: infection in female
PC1 vs PC2
uninfected
infected
8.82 %
−10
−5
0
5
10
−30
−20
−10
0
10
20
30
70.51 %
F
PCA: infection in male
PC1 vs PC2
uninfected
infected
15.55 %
−20
−10
0
10
20
−30
−20
−10
0
10
20
30
59.25 %

**Figure S4. Sex-stratified infection response, related to Figure 3**

(A and B) Hierarchical clustering of the top 50 infection-responsive DEGs in female (A) and male (B) hMdMs. Values are row-wise z-scores.

(C and D) Volcano plots of the infection response in female (C) and male (D) hMdMs. Red, $\beta > 1$ and $q < 0.05$; blue, $\beta < -1$ and $q < 0.05$; grey, not significant.

(E and F) PCA of uninfected and infected hMdMs from female (E) and male (F) donors, using the 1,000 most variable genes.

$n = 7$ female and 7 male donors; effect sizes from sex-stratified paired sleuth models.

S5

### Tested pathways

**All tested pathways (n = 28 gene sets)**

paired Wilcoxon on |b_male| vs |b_female| per gene; BH across all 28 gene sets in this figure

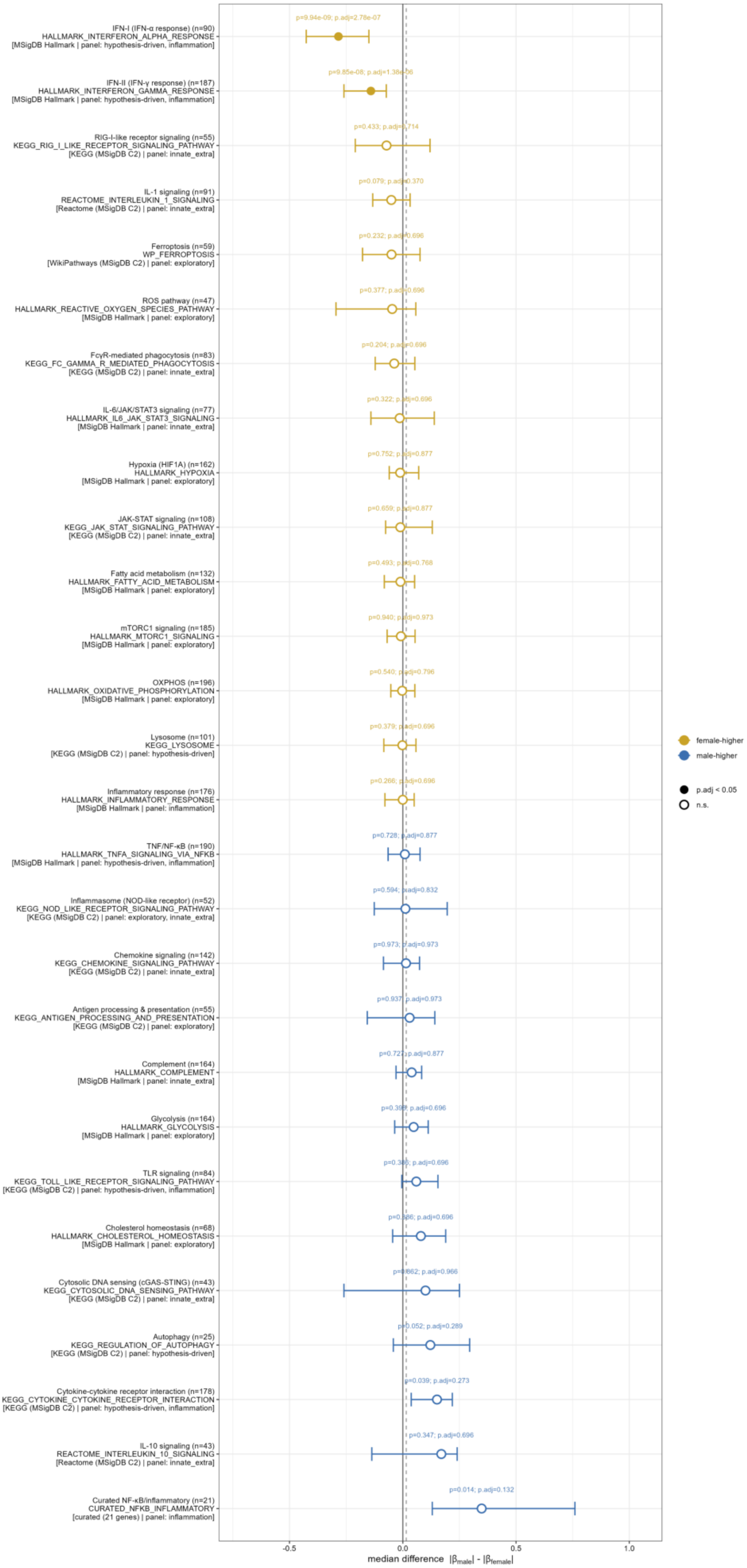



Error bars: bootstrap 95% CI of the median (2000 resamples). Dashed line: genome-wide median (0.015).

**Figure S5. Sex comparison of infection effect sizes across all tested gene sets, related to Figure 3B**

Median difference $|\beta male| - |\beta female|$ for all 28 gene sets tested. Negative values indicate a stronger response in females (yellow), positive values a stronger response in males (blue). Filled symbols, $q < 0.05$; open symbols, not significant. Error bars, bootstrap 95% CI of the median. Dashed line, genome-wide median (0.015). Paired Wilcoxon test on $|\beta male|$ vs $|\beta female|$ per gene, with Benjamini-Hochberg correction across all 28 gene sets. Gene set source and size are indicated.

S6

### HIF1A regulon in DoRothEA

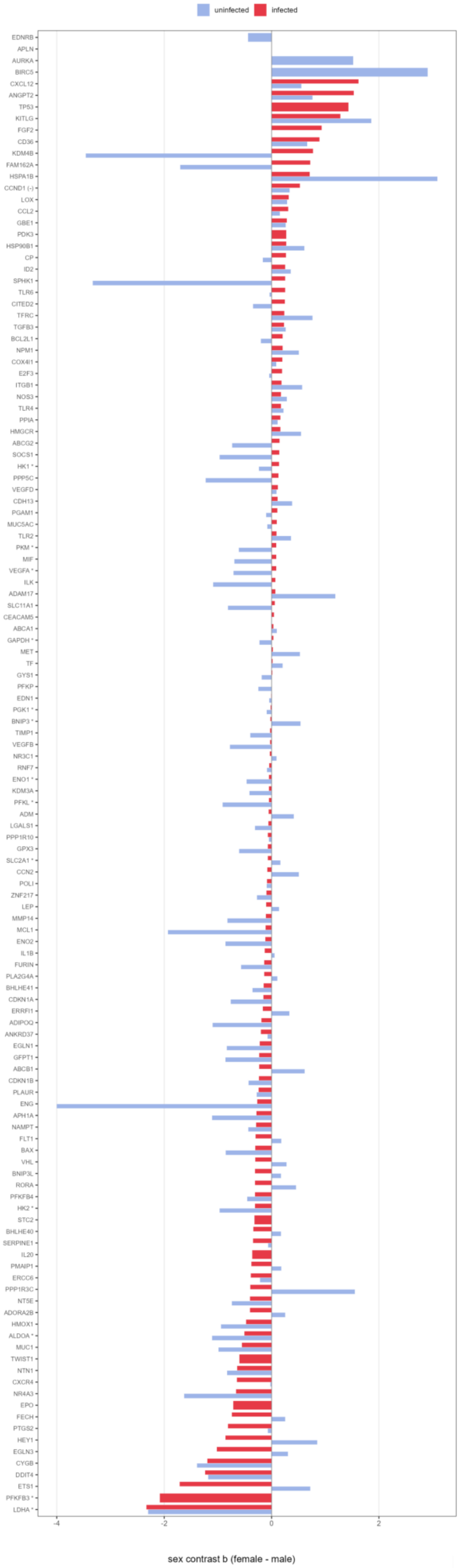


n = 128 targets; ordered by infection contrast
infection: 71/128 male-biased (b<0), binomial p = 0.125
* = core glycolytic/HIF target; (-) = repressed target (mor<0)

**Figure S6. Sex contrast of all HIF1A regulon targets in uninfected and *M. tuberculosis*-infected hMdMs, related to Figure 4D**

Sleuth effect size ($b$, female − male) for all 128 detected HIF1A targets (DoRothEA, confidence A–C) in uninfected (blue) and infected (red) hMdMs, ordered by the infection contrast. Negative values indicate higher expression in male donors. Asterisk (*), core glycolytic targets; (−), targets repressed by HIF1A. In infected hMdMs, 71 of 128 targets were higher in male donors (one-sided binomial test, $p = 0.125$).

$n = 7$ donors per sex. $n = 14$ donors (7 female, 7 male); *M. tuberculosis* H37Rv, MOI 2, 20 hpi. $β$ and $q$ from a paired sleuth model.
